# Identification of SARS-CoV-2 Orf9b kinases and phosphorylation-dependent host protein interactions

**DOI:** 10.64898/2026.12.11.773347

**Authors:** Erome D. Hankore, Tolulope Oyewumi, Mahamadou Djibo, Clara Laffitte, Mary Kay Pflum

## Abstract

Orf9b is a SARS-CoV-2 accessory protein that attenuates immune response by interacting with mitochondrial outer membrane protein 70 (TOM70) to inhibit antiviral response. Orf9b is phosphorylated by endogenous human kinases at S50 and S53, and phosphorylation at S53 is associated with reestablishing innate immune signaling by disrupting Orf9b:TOM70 interactions. However, no studies to date directly probe the impact of Orf9b phosphorylation on binding with TOM70 or other host proteins. Additionally, while limited biochemical evidence implicates some kinases in Orf9b phosphorylation, the kinases responsible for site-specific phosphorylation of S53 are not known. Using kinase-catalyzed crosslinking and immunoprecipitation (K-CLIP) and proteomics, we report the discovery of three new Orf9b protein kinases in HEK293 cells, and that S50A is a phosphorylation-enhancing mutation. Importantly, phosphorylated Orf9b (p-Orf9b) associated with 80 proteins, including TOM70, which challenges the hypothesis that p-Orf9b has diminished interaction with TOM70. Instead, we report an unprecedented role for Orf9b phosphorylation at S53 in facilitating association with numerous host factors, which include previously established Orf9b interactors. The kinases and associated proteins of Orf9b discovered here promote the full characterization of SARS-CoV-2 immune evasion, which could ultimately reveal new therapeutic targets for treating COVID-19.

## Introduction

Severe acute respiratory syndrome 2 (SARS-CoV-2) is the virus responsible for the global COVID-19 pandemic.^1^ Since the first documented case in December 2019, an estimated 7.1 million deaths have been attributed to COVID-19 (WHO COVID-19 dashboard, October 11, 2026).^2^ SARS-CoV-2 has an RNA-based genome that promotes virulence upon infection of host cells, including through expression of a nucleocapsid protein (N) essential for virion assembly during the lytic stage of the viral life cycle.^3^ An alternative open reading frame (ORF) within the nucleocapsid gene expresses a 98-amino acid (∼11 kDa) accessory protein called Orf9b.^1^ Omics-based analyses of first-wave isolates and downstream variants have shown that elevated Orf9b protein expression correlates with decreased interferon-β (INF-β) secretion in infected cells. Orf9b is thus considered an innate immune antagonist.^4^

Mitochondrial outer membrane protein 70 (mitochondrial import receptor subunit or TOM70) is a key factor in antiviral response and a prominent Orf9b binding partner.^5^ As part of the mitochondrial antiviral signaling (MAVS) pathway, TOM70 binds heat shock protein 90 (Hsp90) to upregulate the expression of nuclear factor kappa B (NF-κB), interferon regulator factor 3 (IFR-3), and interferon regulator factor 7 (IFR-7) thereby increasing interferon production for antiviral response.^6^ Orf9b functions as an allosteric inhibitor of TOM70, engaging the protein through an α-helical interface to suppress MAVS-mediated antiviral signaling (**Figure 1A**, left).^7^ However, isothermal titration calorimetry (ITC) studies showed that Orf9b employs a bipartite inhibition mechanism in which both an ordered helical structure and a disordered tail of Orf9b bind TOM70 to curtail the formation of a TOM70:Hsp90 complex.^8^ Additionally, Orf9b has an established role in triggering ubiquitination of proteins important for inducing the MAVS pathway^9^ and undergoes fold-switching^10^ to modulate binding to host proteins. Together, these findings suggest that Orf9b leverages both structural and post-translational regulatory mechanisms to fine-tune protein-protein interactions critical for innate immune evasion.

**Figure 1.**
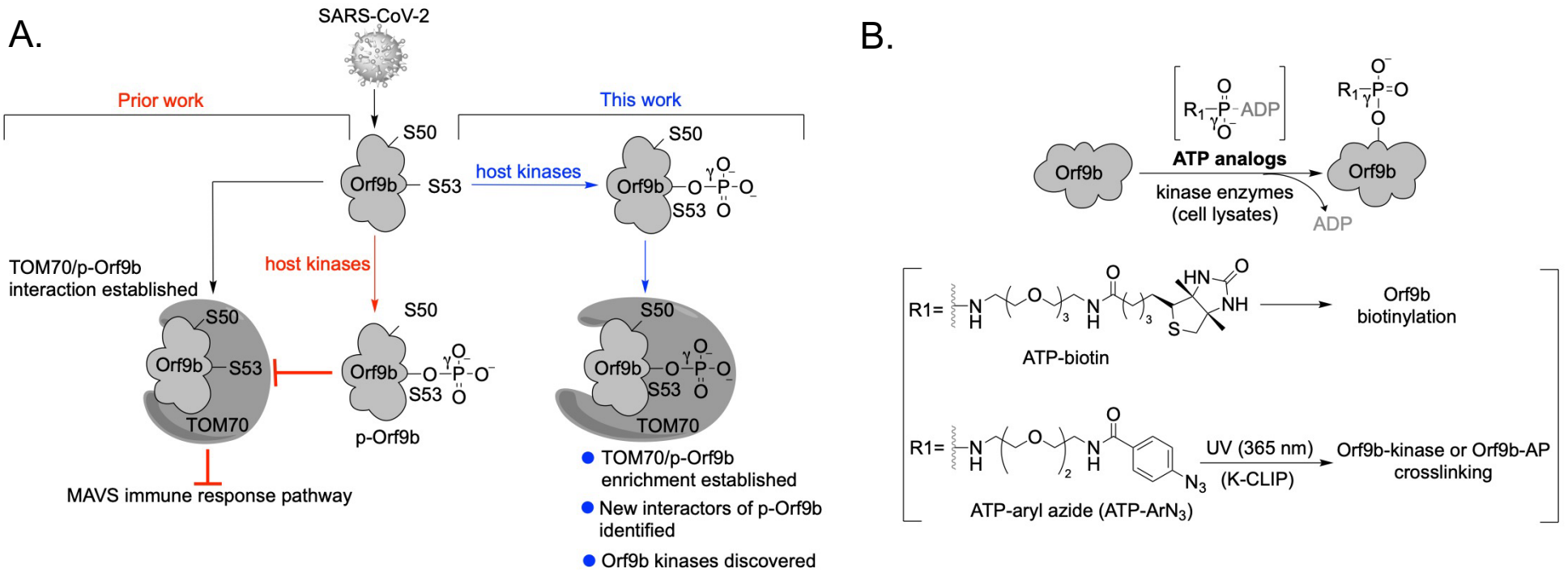
Orf9b expression, phosphorylation, and immune evasion in infected cells. **A)** Prior work (left) has shown that Orf9b binds TOM70 to inhibit the MAVS pathway.^4,8^ Phosphorylated Orf9b (p-Orf9b) has been observed by LC-MS/MS^10^ and is presumed to reduce Orf9b:TOM70 complexing and MAVS response. This work (right) focuses on the discovery of Orf9b kinases and the elucidation of phosphorylation-dependent interactions of Orf9b with TOM70 and other host factors. **B)** ATP analogs used in this study. ATP-biotin^24^ has a biotin group attached at the gamma-phosphate of ATP through a phosphoramidate bond. In the presence of cell lysates, kinase-dependent transfer of the gamma phosphate results in substrate biotinylation. ATP-aryl azide (ATP-ArN_3_)^22^ similarly transfers an aryl azide group to Orf9b upon phosphorylation by kinases in K-CLIP reactions. Orf9b is covalently linked to kinases and associated proteins (AP) through UV-catalyzed and proximity-based crosslinking reactions.

SARS-CoV-2 variants that display enhanced immune evasion through Orf9b expression are associated with substantial changes in dynamic phosphorylation of host proteins associated with innate immune response, neutrophil degradation, cytokine signaling, infectious disease, platelet activation, and interferon signaling.^4,11^ Importantly, Orf9b itself undergoes phosphorylation at S50 and S53.^12,13^ Phosphorylation at S53, which is more prevalent, is presumed to restore innate immune signaling by disrupting the interaction between Orf9b and TOM70. Evidence to support phosphorylation-dependent Orf9b-TOM70 association includes a co-crystal structure of non-phosphorylated Orf9b and TOM70 using recombinant protein expression and purification in *E. coli*.^7^ In addition, phosphomimetic mutations to glutamate at S53 (S53E) markedly decreased TOM70 co-immunoprecipitation with Orf9b.^4,12^ However, protein phosphatase PPM1A, a known Orf9b interactor, enriched equally with both S53E and S53A Orf9b mutants.^14^ These opposite findings highlight a possible dual role for phosphorylated Orf9b (p-Orf9b) in which phosphorylation may enhance interactions with certain host proteins while diminishing them for others.

To our knowledge, no published studies have directly investigated how phosphorylation of Orf9b at both S50 and S53 impacts interaction with host proteins, including TOM70. Structural studies have generally used proteins expressed and purified from *E. coli*.^7,8^ However, because *E. coli* lacks the extensive protein kinase signaling networks characteristic of mammalian cells, bacterially expressed Orf9b lacks physiologically relevant phosphorylation modifications.^15^ Importantly, despite their established role in Orf9b-mediated immune response regulation, the host kinases that phosphorylate Orf9b at S53 are unknown. Some Orf9b-interacting kinases have been reported (*e*.*g*., MARK2,^16,17^ MARK3,^14^ and TBK1^18^), but no studies have directly established a kinase–substrate relationship between human protein kinases and Orf9b with respect to phosphorylation at the physiologically relevant S53 phosphosite. With kinase inhibitors used clinically for a variety of ailments,^19^ host kinases responsible for phosphorylating Orf9b might serve as promising anti-viral drug targets, offering new therapeutic avenues for treating COVID-19.

The human genome encodes approximately 518 kinases that form a complex network with substrates to regulate cellular function.^20^ Many substrates have numerous phosphosites, and kinases are themselves regulated by phosphorylation, which complicates the discovery of kinase-substrate relationships.^21^ To address the challenge of discovering kinase-substrate relationships, chemical biology approaches that use ATP analogs are ideally suited to probe Orf9b kinases. For example, ATP-biotin (**Figure 1B**) is accepted by kinases to monitor protein phosphorylation via biotinylation. In addition, ATP-arylazide (ATP-ArN_3_, **Figure 1B**) promotes phosphorylation-mediated UV-activated photocrosslinking to covalently connect kinase, substrates, and associated proteins. A particularly powerful discovery tool using ATP-ArN_3_ is kinase-catalyzed crosslinking and immunoprecipitation (K-CLIP), which has been successfully used to identify kinases that phosphorylate specific substrates.^22^ K-CLIP couples proximity-based labeling by ATP-arylazide with immunoprecipitation of the substrate for kinase identification using LC-MS/MS and proteomics (**Figure 1B, Figure 3A**). In fact, K-CLIP identified myotonic dystrophy kinase-related CDC-42-binding kinase beta (MRCKβ) as a new kinase of the key tumor suppressor p53.^23^ Beyond kinase identification, K-CLIP also promoted identification of associated proteins of the kinase-substrate complex, which provides a snapshot of phosphorylation-mediated protein-protein interactions. The ability to covalently link kinases, substrates, and associated proteins in a phosphorylation-dependent manner makes K-CLIP an ideal approach for discovering Orf9b kinases and interactions.

We applied K-CLIP to lysates of HEK293 cells transfected with wild-type and phosphorylation-deficient mutant Orf9b to discover human kinases that phosphorylate Orf9b. Three new Orf9b protein kinases and 81 additional host proteins were enriched with Orf9b in a phosphorylation-dependent manner, including TOM70 (**Figure 1A**, right). Our data align with previous studies stressing the importance of S53 as a significant Orf9b phosphosite. Interestingly, we found S50A to be a phosphorylation enhancing mutation that increases Orf9b phosphorylation. With the p-Orf9b-mediated recruitment of 84 host proteins observed by K-CLIP, including TOM70, the data challenge the prevailing paradigm that p-Orf9b exhibits diminished interactions with host proteins.

## Methods

### Transfection into HEK293 cells

For overexpression in HEK293 cells, FLAG-tagged (C-terminal) Orf9b plasmids were generated by GenScript in a pcDNA3.1(+)-C-DYK backbone. Orf9b plasmids with S50A, S53A, and both S50A and S53 mutations (double mutant/DM) were prepared similarly. HEK293 (ATCC, CRL-1573) cells were maintained in Dulbecco’s Modified Eagle Medium (DMEM, gibco 12430-047) containing 10% fetal bovine serum (FBS, gibco A52567-01) and 1x antibiotic antimycotic solution (Sigma, A5955) and always grown at 37 °C under 5% CO_2_. Cells were grown in T-175 flasks to 90% confluency. After washing with 6 ml of Dublecco’s phosphate buffer saline (DPBS, gibco, 14190-144), cells were detached by digesting with 4 ml of trypsin (0.25% Trypsin-EDTA, gibco, 25200-056) for 5 min at 37 °C. Trypsin was diluted with 12 ml of cell culture maintenance media (DMEM/FBS/antibiotic) and the cell suspension was transferred to sterile 50 ml centrifuge tubes. After centrifuging at 1000xg for 5 min, the liquid was aspirated and cell pellet resuspended in 1 ml of media (DMEM/FBS/antibiotic). Resuspended cells (100 µL) were transferred into 10 ml of media in T-75 culture flasks. At 70% confluency, 10 µg of plasmid was used for transfection into HEK293 cells using the jetPRIME transfection reagent (Polyplus, 89129-924) following the manufacturer’s instructions. Negative controls (no transfection) were subjected to the transfection protocol in the absence of plasmid. Transfected cells were harvested after 48 hours by aspirating the culture media and washing with cold 6 ml DPBS and digesting with cold 0.25% trypsin (2 ml, 5 min at 37 °C). Trypsin was neutralized with 6 ml of cold culture medium and centrifuged at 4 °C and 1000xg after transferring to a sterile 50 ml centrifuge tube. After aspirating liquid, the cell pellet was resuspended in 1 ml DPBS and transferred to sterile 1.5 ml microcentrifuge tubes. Cells were centrifuged for 5 min at 1000xg. The liquid was aspirated and cells pellets were stored at -80 °C until use.

### Cell Lysis and Protein Quantification

Cell pellets were thawed in ice and resuspended in lysis buffer (50 mM HEPES buffered to pH 8.0 (EMD Millipore, 5320), 150 mM NaCl (Fisher, BP358), 0.5% Triton X-100 (Fisher, BP151), 10% glycerol (Fisher, BP229-1), 100X protease inhibitor cocktail (GenPot, P3100-20)). The suspension was gently rocked at 4 °C for 30 minutes followed by centrifugation at 14,000xg for 10 minutes at 4°C. Protein concentration was quantified using a Bradford assay with Bradford dye purchased from BioRad by following the manufacturer’s instructions.

### Chemical Synthesis and Quantification of ATP Analogs

ATP analogs ATP-biotin^24^ and ATP-aryl azide (ATP-ArN_3_)^22^,^25^ were synthesized following established synthesis procedures.

### Kinase Reactions with ATP Analogs

Lysates of nontransfected cells or cells transfected to express wild-type (Orf9b-WT), single mutant (Orf9b-S50A, Orf9b-S53A), or double mutant (Orf9b-DM) Orf9b were reacted with either ATP-biotin or ATP-ArN_3_ in a HEPES assay buffer at pH 7.6 (500 mM HEPES, 1500 mM NaCl, 100 mM MgCl_2_ (Fisher, M33), 100 mM KCl (Sigma, P3911)). Kinase reactions were performed by mixing ATP analog (5 mM ATP-biotin or 6 mM ATP-ArN_3_) and desired quantities of lysate. Reactions with ATP-biotin were with 300 *µ*g or 1 mg lysate. Reactions with ATP-ArN_3_ contained 1 mg of lysate. The total reaction volume was 100 *µ*l. Microcentrifuge tubes containing the reaction mixture were placed in thermal shakers set to 31°C and 300 rpm for 2 hours. For reactions with ATP-ArN_3_ (K-CLIP), reactions were exposed to UV light (365 nm) during the 2-hour reaction period.^22^ A negative control for UV exposure was included by covering microcentrifuge tubes containing wild-type Orf9b and ATP-ArN_3_ with foil to eliminate exposure to UV. All kinase reactions were performed in triplicates.

### Streptavidin Enrichment for Kinase Reactions with ATP-biotin

Following kinase reactions with ATP-biotin, 10% of the reaction was saved as input. The remaining sample was diluted to a total volume of 400 μL with phosphate buffered saline (PBS) at pH 7.2 (100 mM phosphate, 150 mM NaCl). Excess ATP-biotin was removed by centrifuging twice in PBS-conditioned 3 kDa centriprep filter columns (EMD Millipore, UFC500396) at 4°C and 14,200 × g for 30 minutes. After filtration, samples were collected and diluted with PBS (up to 400 μL). Streptavidin resin beads (250 μL streptavidin-CY5 bead slurry, GenScript, L0053) were pre-washed twice with 500 μL of PBS by centrifuging at 0.5×g for 1 minute. Diluted reaction samples were transferred to the washed streptavidin beads and incubated for 1 hour at room temperature with rotation. The resin was washed ten times with 500 μL PBS and then twice with 500 μL water with centrifugation at 0.5×g for 1 minute between each wash to remove nonspecific binders. Streptavidin-bound biotinylated proteins were eluted by shaking for 30 minutes (300 rpm and 50°C) after adding 200 μL of 80 % acetonitrile, 1 % glacial acetic acid, and 0.1 % formic acid solution. The eluate (collected by centrifuging at 0.5×g for 2 minutes) was concentrated using a SpeedVacuum concentrator (Thermo, Savant SDP131DDA) and resuspended in 20 μL of 1X Laemmli sample buffer (BioRad, 161047) containing 2-mercaptoethanol (Sigma, 3148). The resuspended samples were denatured by heating at 85°C for 3 minutes and resolved on 16% polyacrylamide gels by SDS-PAGE (EZ-Run prestained ladder, Fisher Scientific BP3603500). Electroblotting was performed at 90 V for 150 minutes to transfer proteins to a PVDF membrane (Millipore, IPVH00010). The PVDF membrane was incubated first with 5% BSA (GenDEPOT, A0100), second with FLAG monoclonal antibody (Sigma, F3165 prepared at 1:10,000 dilution), and third with anti-mouse secondary antibody (abcam, AB97040 prepared at 1:10,000 dilution) for one hour each. Membranes were visualized using an iBright imager (ThermoScientific) after exposure to horseradish peroxidase substrates (Thermo, 37074). Bands were quantified using instrument software. The intensity of the band for the wild-type Orf9b was set to 100% and used to generate a percentage intensity for the remaining Orf9b mutants. Significance was calculated in a two-tailed unpaired Student t-test performed using GraphPad Prism version 8.0.

### Kinase Reactions with ATP-ArN_3_ (K-CLIP) for Proteomics

Kinase reactions were completed in three independent trials. Each trial was performed using 3 mg of lysate using kinase reactions carried out in three fractions at a total reaction volume of 100 *µ*l as described next. ATP-ArN_3_ (5 mM) and lysate (1 mg) were combined in HEPES assay buffer at pH 7.6 (500 mM HEPES, 1500 mM NaCl, 100 mM MgCl_2_,100 mM KCl). Microcentrifuge tubes containing reaction mixtures were placed in thermal shakers set to 31 °C and 300 rpm for 2 hours under UV light (365 nm). Orf9b-WT reactions covered with foil were included as UV exposure controls. Following the reaction, 1 mg reaction fractions of each lysate were combined and 15% (v/v) of the reaction was set aside as input control. The remaining reaction mixture was diluted to 500 *µ*l with cell lysis buffer and immunoprecipitated (IP) with FLAG affinity beads (45 *µ*L bead slurry (Sigma, A2220), pre-washed twice with 500 μL of PBS). The diluted reaction solution was added to the pre-washed beads and gently rocked at 4°C for 16 hours. After centrifugation (1 min, 14,200xg) and removing supernatant, the beads were resuspended in 45 *µ*l 2x Laemmeli containing 2-mercaptoethanol and denatured by heating at 85°C for 3 min. The samples were centrifuged (1 min, 14,200 x g) and 15 % of eluted sample (v/v) was saved for western blotting to analyze IP efficiency. The remaining eluted sample was subjected to SDS-PAGE on 16% polyacrylamide gels at 100 V for 30 minutes or until proteins reached the resolving gel. The gels were stained with Sypro Ruby protein gel stain (S12001) following the manufacturer’s instructions. The protein bands in Sypro-stained gels were then excised under green light using the iBright imager in preparation for in-gel trypsin digestion.

### In-Gel Trypsin Digestion and LC-MS/MS

The excised bands were cut into 1 mm cubes, transferred into 1.5 ml microcentrifuge tubes, and placed in 200 *µ*L 50 mM NH_4_HCO_3_ (Fluka, 09830) prepared in LC-grade water. After 10 minutes NH_4_HCO_3_ was removed and 250 *µ*L of LC-grade acetonitrile (MeCN, Fisher, A998-4) was added to each sample. After 10-15 minutes, acetonitrile was removed and 250 *µ*L of 50 mM NH_4_HCO_3_ was added to the samples for 5 min followed by 250 *µ*L of MeCN. The gel cubes were kept in NH_4_HCO_3_/MeCN for 15 minutes. The NH_4_HCO_3_/MeCN solution was removed and 250 *µ*L of acetonitrile was added for 10 minutes. After removing acetonitrile, the samples were dried by removing residual acetonitrile in a SpeedVacuum concentrator (Thermo, Savant SDP131DDA) for 10 minutes. After adding 250 *µ*L of reducing buffer solution (50 mM TCEP (MilliporeSigma, C4706-2G) in 25 mM NH_4_HCO_3_), the samples were incubated for 20 mins at 37 °C. The reducing buffer was removed and 250 *µ*L of freshly prepared alkylation buffer (20 mg/mL iodoacetamide (MilliporeSigma, I6125) in 50 mM NH_4_HCO_3_) was added to the cubes. The tubes were covered with foil and rocked at room temperature for 1 hour. After removing the alkylation solution, gel cubes were washed three times by incubating with 250 *µ*L of a 1:1 mixture of 50 mM NH_4_HCO_3_ and acetonitrile. Following the third wash, 250 *µ*L of acetonitrile was added to the samples for 5-10 minutes. Acetonitrile was removed and the samples were dried under vacuum in a SpeedVacuum concentrator for 10 minutes. Trypsin (20 *µ*g, Sigma T6567) was resuspended in a 1 mL solution containing 100 *µ*L of 1 mM HCl and 900 *µ*L gel digestion buffer (40 mM NH_4_HCO_3_ and 9% (v/v) acetonitrile in water). Dissolved trypsin (300 *µ*L) was added to the dried gel cubes. Samples were covered in foil and incubated at 37 °C for at least 16 hours. The samples were then centrifuged and placed on ice. The supernatant (digested peptides) was transferred into new 1.5 ml low binding microcentrifuge tubes. Extraction buffer containing 0.1% analytical grade formic acid (1ml ampules from ProteoChem, LC6201) in a 1:1 solution of acetonitrile and water was added to the gel cubes. The gel cubes were sonicated for 15 mins and centrifuged. The sonicated solution was collected and added to the trypsin digested peptides followed by mixing and spinning down. After drying in a SpeedVacuum concentrator, the samples were analyzed by LC-MS/MS. All solutions used for sample preparation prior to LC-MS/MS analysis were prepared with HPLC-grade solvents.

### LC-MS/MS Analysis and Proteome Discoverer

Samples were analyzed on a Thermo Scientific Orbitrap Eclipse Tribrid mass spectrometer coupled to a Vanquish Neo UHPLC system. Peptides were loaded onto an Acclaim PepMap 100 trap column (100 μm × 2 cm, C18, 5 μm, 100 Å) and separated on an IonOpticks Aurora® Ultimate™ XT C18 analytical column (75 μm × 25 cm). Peptides separation was achieved using a 45-min gradient from 1% to 45% solvent B (80% acetonitrile, 0.1% aqueous formic acid) at a flow rate of 250 nL/min, with solvent A consisting of 0.1% aqueous formic acid. Mass spectrometric analysis was performed in data-dependent acquisition (DDA) mode using a nano-electrospray ionization source. MS1 spectra were acquired at a resolution of 120,000 over an m/z range of 375–1500, with an RF lens setting of 30%. MS2 was acquired in the ion trap using collision energy at 28%, a 0.7 m/z isolation window, an AGC target of 110%, and a maximum injection time of 50 ms. Raw data were processed with label-free quantification using Proteome Discoverer 2.5, searching against the Human Uniprot FASTA database (downloaded March 30, 2021, 20,381 entries). Database searching was performed using the Sequest NT and Percolator algorithms. Search parameters allowed up to 2 missed cleavages from trypsin digestion. Carbamidomethylation of cysteine was specified as a fixed modification, while oxidation of methionine, deamidation of asparagine and glutamine, and N-terminal acetylation were included as variable modifications. A false discovery rate (FDR) threshold of 1% was applied at both the protein and peptide level for high-confidence identifications.

### Proteomics Data Analysis

To account for proteins nonspecifically bound to beads, fold enrichment relative to nontransfected lysates was calculated for wild type and Orf9b mutants by dividing the raw abundance of each protein in the experimental samples (wild type/no UV, wild type, S50A, S53A, and DM) by the protein’s raw abundance in nontransfected samples within the same trial. Excluding nontransfected samples, all other samples (wild type/no UV, wild type, S50A, S53A, and DM) were normalized by dividing the abundance of each protein by the abundance of Orf9b within each trial. Enriched proteins were identified by dividing the normalized abundance of each protein in wild type, S50A, or S53A samples by the same protein’s normalized abundance in the wild type/no UV sample within the same trial. Proteins meeting the following criteria were identified as enriched: (a) proteins observed greater than 1.4-fold relative to nontransfected samples, and (b) proteins enriched greater than 1.4-fold relative to the negative control (wild type/no UV). Finally, to distinguish proteins enriched in wild type or S50A samples, normalized abundance of a protein in either wild type or S50A samples were divided by the normalized abundance of the same protein in the other samples (wild type, S53A, and DM) within the same trial. Hit proteins were required to maintain 1.4-fold or greater in at least 2 out of 3 trials.

### Kinase Validation with CDK2/cyclin E

Orf9b was immunoprecipitated from lysates (500 ug) of nontransfected cells or cells transfected to express wild-type (Orf9b-WT), single mutant (Orf9b-S50A, Orf9b-S53A), or double mutant (Orf9b-DM) Orf9b by incubating lysates with FLAG affinity beads (12 *µ*L slurry, prewashed as described previously) for at least 16 hours at 4 °C. The bound beads were washed twice with HEPES cell lysis buffer. The *in vitro* kinase reaction was initiated by adding 500 ng of recombinant CDK2/cyclin E (Enzo BML-SE269-00100 or ThermoFisher PV6295), 0.1 mM ATP, and HEPES assay buffer to the Orf9b-bound FLAG beads. Negative control reactions were done in the absence of CDK2/cyclin E. The total reaction volume was 100 *µ*l. *In vitro* reactions were incubated in a thermal shaker at 37 °C and 300 rpm for 2 hours. After centrifuging and removing the supernatant, the beads were resuspended in 2x Laemmelli solution containing 2-mercaptoethanol and heat-denatured for 3 minutes at 85 °C. For input analysis, 10% of the reaction mixture was resolved by SDS-PAGE using a 16% polyacrylamide gel. Proteins were then transferred to a PVDF membrane and analyzed by western blotting using a FLAG monoclonal antibody and an anti-mouse secondary antibody followed by exposure to horseradish peroxidase substrates (Thermo, 37074) for chemiluminescence readout and imaging. The remaining eluate was resolved by SDS-PAGE on a separate 16% polyacrylamide gel and stained with Pro-Q Diamond phosphoprotein gel stain (Invitrogen, P33301) according to the manufacturer’s instructions. The western blot and ProQ stained gel were imaged on an iBright imager and band intensities were quantified using instrument software. The intensity of p-Orf9b bands in ProQ stained gels was normalized by dividing by the Orf9b bands in the input for quantification. CDK2 was validated as an Orf9b kinase in at least three independent trials. Significance was calculated using a one-way Student t-test (when comparing only two samples) or a one-way ANOVA (when comparing more than two samples) in GraphPad Prism version 8.0.

## Results

### Orf9b S50A is more phosphorylated than wild-type Orf9b

A prerequisite for K-CLIP is active phosphorylation of Orf9b. Orf9b phosphorylation has been inferred from coimmunoprecipitation of wild-type or mutant Orf9b with TOM70^4^ and observed using *in vitro* assays that provide indirect measurements of phosphorylation.^14^ Although liquid chromatography–tandem mass spectrometry (LC-MS/MS) has been used to directly detect Orf9b phosphorylation,^10^ we employed ATP-biotin to initially monitor kinase-catalyzed modification of Orf9b through a simplified experimental workflow.^24^ Kinase-catalyzed biotinylation by ATP-biotin can be quantified as a direct measure of kinase-mediated Orf9b phosphorylation (**Figure 1B**) prior to K-CLIP analysis.

ATP-biotin and lysates of HEK293 cells expressing Orf9b-FLAG were incubated, followed by enrichment of biotinylated Orf9b with streptavidin, which was monitored by western blotting using a FLAG monoclonal antibody. Enrichment of biotinylated wild-type Orf9b (Orf9b-WT) was observed (**Figure 2A**, lane 1), which agrees with previous reports of Orf9b phosphorylation.^12^ To evaluate S50 and S53 phosphosites, Orf9b mutants in which S50 and S53 were mutated to alanine (Orf9b-S50A and Orf9b-S53A) were also tested. Interestingly, increased enrichment of biotinylated Orf9b-S50A mutant relative to the Orf9b-WT was observed (**Figure 2A**, compare lane 2 to lane 1). In contrast, Orf9b-S53A and an S50A/S53A double mutant (Orf9b-DM) were enriched comparable to the wild type (**Figure 2A**, compare lanes 3 and 4 with lane 1). Quantification of four independent trials confirmed a higher (1.5-fold, *p* = 0.051) enrichment of biotinylated Orf9b-S50A compared to Orf9b wild type (**Figure 2B)**. These unexpected findings suggest that S50A enhances phosphorylation of Orf9b.

**Figure 2.**
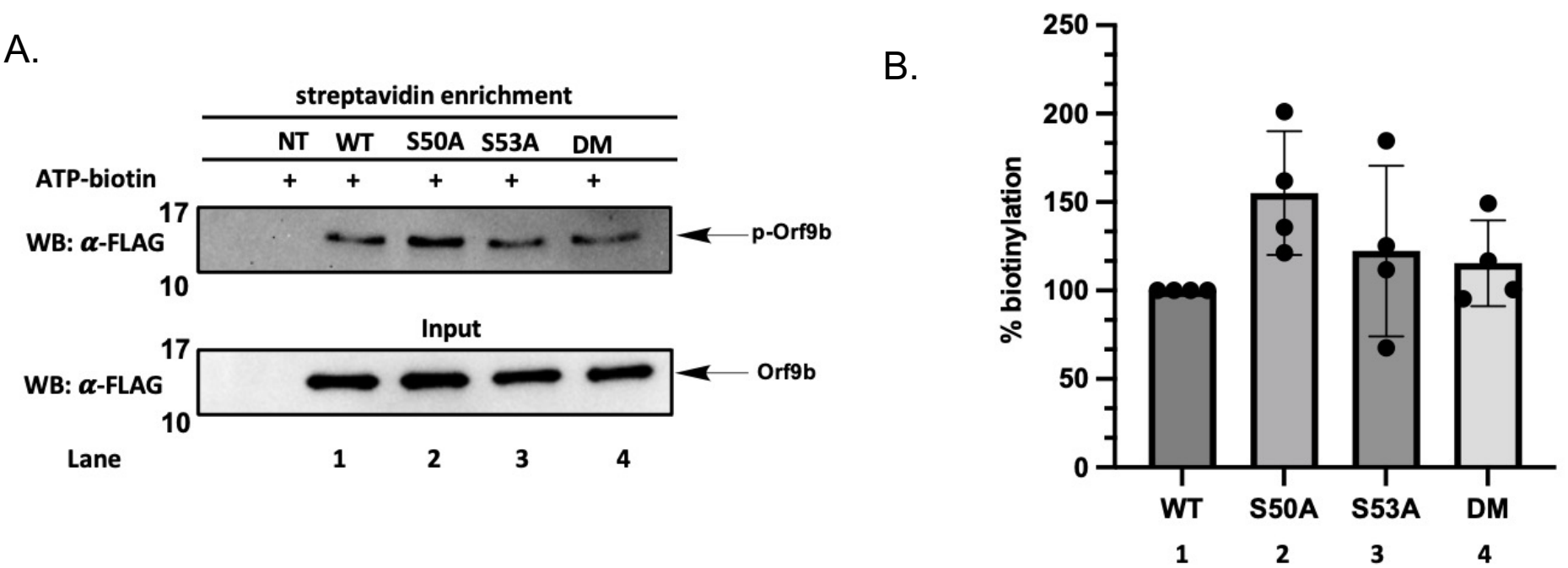
Biotinylation of Orf9b-FLAG by ATP-biotin in HEK293 lysates. **A)** Cell lysates from nontransfected (NT) cells or cells transfected to express wild type (WT), single mutant (S50A or S53A), or double mutant (S50A/S53A, DM) Orf9b were incubated with ATP-biotin and enriched with streptavidin, followed by western blotting (WB) with a FLAG monoclonal antibody (α-FLAG). **B)** Quantification of band intensities of biotinylated Orf9b from four independent trials with WT (lane 1) set to 100%, and with mean and standard error shown. Independent trials and quantified data are shown in **Figure S1**.

### Kinase-catalyzed crosslinking and immunoprecipitation for Orf9b kinase discovery

With active phosphorylation of Orf9b confirmed in HEK293 cells, kinase-catalyzed crosslinking and immunoprecipitation (K-CLIP) followed by LC-MS/MS and proteomics was used to identify human kinases of Orf9b.^22^ ATP-aryl azide (ATP-ArN_3_, **Figure 1B**) is a UV-activated crosslinker that has been employed through K-CLIP to discover kinases of protein substrates. UV irradiation of lysates incubated with ATP-ArN_3_ covalently attaches a substrate to kinases in its proximity. Substrates are then immunoprecipitated and trypsin digested to identify enriched kinases by LC-MS/MS (**Figure 3A**). To apply K-CLIP, lysates expressing wild-type or mutant (S50A, S53A, or double mutant) Orf9b (**Figure S2A**) were incubated with ATP-ArN_3_ for kinase-catalyzed crosslinking. Additionally, negative controls without UV irradiation or transfection were included. Following crosslinking, higher molecular weight crosslinked complexes were observed at a higher level with the S50A mutant compared to other Orf9b samples (**Figure 3B**, compare lane 4 to other lanes). After immunoprecipitation for full K-CLIP, western blotting revealed uniform levels of Orf9b for all immunoprecipitated samples (**Figure 3B**, lanes 2-6).

**Figure 3.**
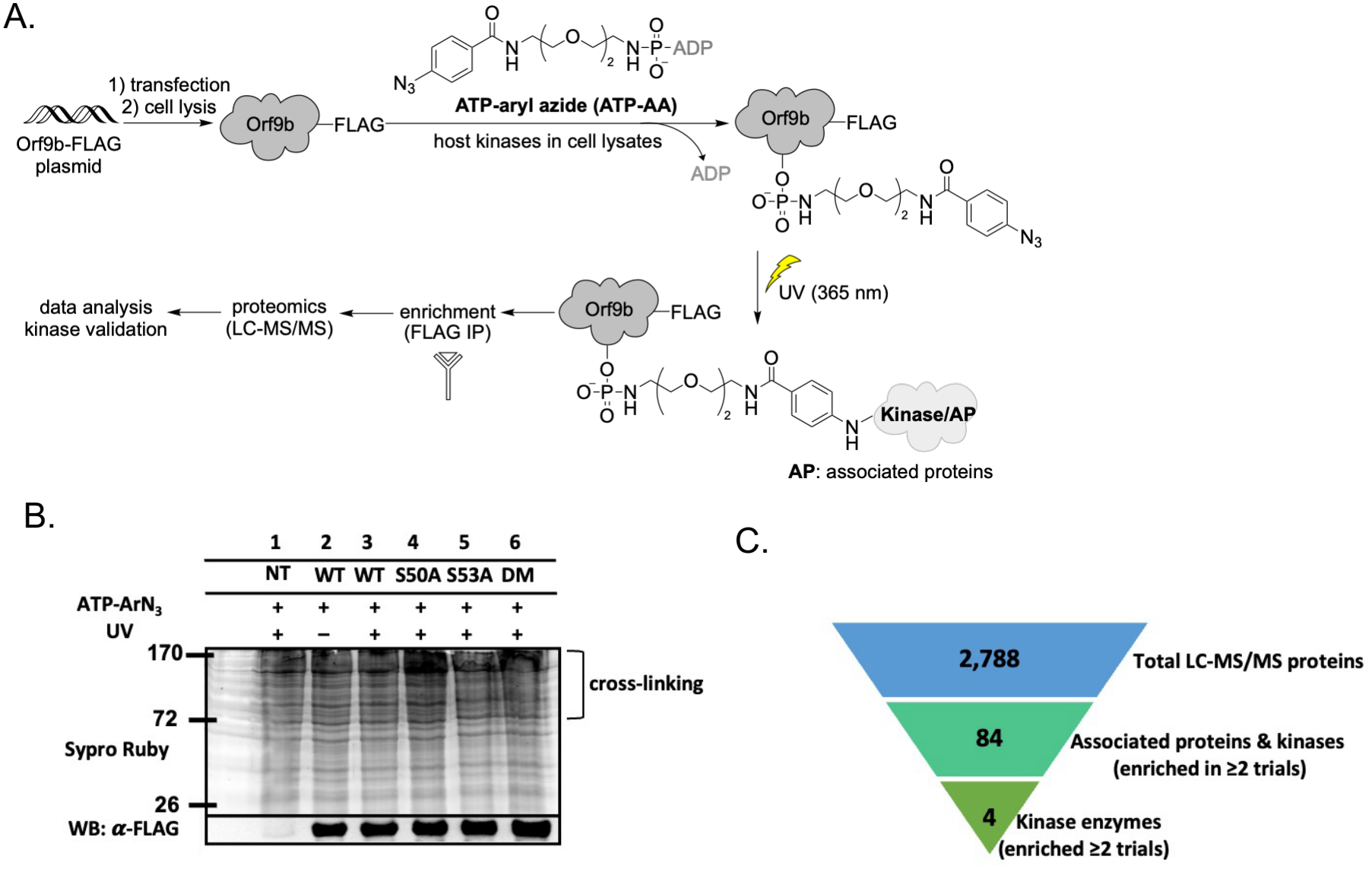
K-CLIP assisted Orf9b kinase and associated protein discovery. **A)** Kinase-catalyzed crosslinking and immunoprecipitation (K-CLIP) workflow. Kinase discovery begins with reactions of Orf9b-FLAG containing HEK293 lysates and ATP-ArN_3_. Orf9b-FLAG is subsequently immunoprecipitated using a FLAG monoclonal antibody and analyzed by LC-MS/MS to identify kinases. **B)** Cell lysates from nontransfected (NT) cells or cells transfected to express wild type (WT), single mutant (S50A or S53A), or double mutant (S50A/S53A, DM) Orf9b-FLAG were incubated with ATP-arylazide under UV light and visualized with Sypro Ruby total protein stain after crosslinking. After enrichment via the FLAG tag, samples were visualized with western blotting with a FLAG antibody as an immunoprecipitation control. Replicate trials are shown in **Figure S2B. C)** Summary of K-CLIP-assisted enrichment and proteomics for S50A Orf9b-FLAG from HEK293 lysates. Kinase and associated protein hits were identified from the 2,788 total proteins using a threshold of >1.4-fold enrichment in Orf9b-S50A-FLAG samples relative to both nontransfected and non-irradiated Orf9b-WT samples, which identified 80 non-kinase associated proteins and 4 kinase enzymes (3 protein kinases and 1 small molecule kinase).

For proteomics analysis of the K-CLIP samples, immunoprecipitated samples were trypsin-digested, and peptides were analyzed by LC-MS/MS. Proteomics analysis identified a total of 2,788 proteins. To identify hits, proteins nonspecifically bound to the beads were removed if the raw abundance of each protein in the nontransfected samples was higher than in transfected samples within the same trial. To identify crosslinked and enriched proteins, all proteins in the transfected samples (Orf-9b-WT, Orf9b-S50A, Orf9b-S53A, and Orf9b-DM) were initially normalized to the level of Orf9b by dividing the abundance of each protein by the abundance of Orf9b within each trial. Enriched proteins were identified by comparing the crosslinked Orf9b-WT (with UV) sample to the uncrosslinked Orf9b-WT (no UV) negative control sample within the same trial, with a minimum 1.4-fold enrichment expected in at least 2 out of 3 independent trials. Surprisingly, no kinases were reproducibly enriched in UV-irradiated crosslinked compared to uncrosslinked Orf9b-WT samples (**Table S1A**). Similar analyses of Orf9b-S53A and Orf9b-DM compared to uncrosslinked Orf9b-WT (no UV) samples also showed no significant enrichment of kinases (**Tables S1C, S1D**). Having observed that Orf9b-S50A is more phosphobiotinylated in reactions with ATP-biotin (**Figure 2B**) and more crosslinked in reactions with ATP-ArN_3_ (**Figure 3B**), we hypothesized that kinases would be enriched with Orf9b-S50A rather than Orf9b-WT due to the phosphorylation enhancing effect of the S50A mutation.

To identify enriched kinases in the Orf9b-S50A samples, an enrichment threshold of 1.4-fold relative to uncrosslinked Orf9b-WT (no UV) samples in at least 2 out of 3 independent trials was required. In this case, a total of 84 enriched proteins were observed, including three protein kinases (**Figure 3C**): mitogen-activated protein kinase kinase kinase 4 (MAP4K4), ribosomal protein S6 kinase (RPS6K), cyclin-dependent kinase 2 (CDK2) (**Table 1**, kinases rows 3, 4, and 6). In addition, CDK2 and RPSK6 kinases were enriched in Orf9b-S50A relative to Orf9b-WT, Orf9b-S53A, and Orf9b-DM samples in two out of three trials, suggesting preferred phosphorylation uniquely to the S53 phosphosite. For example, Orf9b-S50A enriched CDK2 at 1.8-fold relative to uncrosslinked Orf9b-WT (no UV) samples and 2.2-fold relative to Orf9b-S53A samples. Similarly, RPSK6 enriched in Orf9b-S50A relative to non-crosslinked Orf9b-WT samples at 2.3-fold and to Orf9b-S53A at 5.2-fold (**Table S2A**). Taken together, CDK2 and RPSK6 kinases likely preferentially phosphorylate Orf9b at S53.

**Table 1.** Kinases and Selected Associated Proteins Enriched with Orf9b-S50A K-CLIP*.

|  | **ACCESSION** | **PROTEIN** | **Phosphosite** | **AVERAGE FOLD ENRICHMENT** |  |  | **NUMBER OF ENRICHED TRIALS** |  |
|  |  |  |  | **S50A/NT** | **S50A/NoUV** | **S50A/WT** | **S50A/NoUV** | **S50A/WT** |
|---|---|---|---|---|---|---|---|---|
|  | **P0DTD2** | **ORF9b protein** |  | **37.43** | **1.00** | **1.00** | **0** | **0** |
|  | **O94826** | **Mitochondrial import receptor subunit TOM70** |  | **5.70** | **1.46** | **1.74** | **2** | **2** |
| **Kinases** | **O95819** | **Mitogen-activated protein kinase kinase kinase kinase 4** | **Ser/Thr** | **3.10** | **3.78** | **3.24** | **2** | **2** |
|  | **Q15418** | **Ribosomal protein S6 kinase alpha-1** | **Ser/Thr** | **2.94** | **2.27** | **2.84** | **2** | **2** |
|  | **Q9UHJ6** | **Sedoheptulokinase** | **N/A** | **1.79** | **1.80** | **2.27** | **2** | **2** |
|  | **P24941** | **Cyclin-dependent kinase 2** | **Ser/Thr** | **1.61** | **1.81** | **1.05** | **2** | **2** |
| **Kinase associated proteins** | **Q8N5C8** | **TGF-beta-activated kinase 1 and MAP3K7-binding protein 3** |  | **2.04** | **2.76** | **∞** | **2** | **2** |
|  | **P14635** | **G2/mitotic-specific cyclin-B1** |  | **1.89** | **2.45** | **2.61** | **2** | **2** |
| **Associated Proteins** | **H3BR10** | **Small leucine-rich protein 1** |  | **∞** | **∞** | **∞** | **3** | **3** |
|  | **P14314** | **Glucosidase 2 subunit beta** |  | **2.86** | **3.10** | **3.83** | **3** | **3** |
|  | **Q14CX7** | **N-alpha-acetyltransferase 25, NatB auxiliary subunit** |  | **2.96** | **2.76** | **2.95** | **3** | **3** |
|  | **P82650** | **28S ribosomal protein S22, mitochondrial\*** |  | **1.65** | **2.38** | **3.13** | **3** | **2** |
|  | **Q9NWY4** | **Histone PARylation factor 1** |  | **3.96** | **2.31** | **3.44** | **3** | **2** |
|  | **Q7Z2W9** | **39S ribosomal protein L21, mitochondrial\*** |  | **∞** | **∞** | **∞** | **2** | **2** |
|  | **Q9BY42** | **Replication termination factor 2** |  | **∞** | **∞** | **∞** | **2** | **2** |
|  | **Q9UIJ7** | **GTP:AMP phosphotransferase AK3, mitochondrial\*** |  | **2.04** | **3.23** | **1.78** | **2** | **2** |
|  | **Q969S9** | **Ribosome-releasing factor 2, mitochondrial\*** |  | **1.90** | **2.00** | **5.70** | **2** | **2** |
|  | **Q9H2K0** | **Translation initiation factor IF-3, mitochondrial\*** |  | **1.78** | **1.73** | **2.19** | **2** | **2** |
|  | **Q8WU68** | **Splicing factor U2AF 26 kDa subunit** |  | **8.12** | **1.77** | **1.97** | **2** | **2** |
|  | **O60524** | **Nuclear export mediator factor NEMF** |  | **3.33** | **1.91** | **1.88** | **2** | **2** |
|  | **Q9UBQ5** | **Eukaryotic translation initiation factor 3 subunit K** |  | **1.57** | **1.99** | **2.19** | **2** | **2** |

\*A complete list can be found in Table S3. Proteins in each category are arranged first by enrichment values to nonirradiated Orf9b-WT samples (no UV) and second by number of enriched trials. Averages are those of enriched trials. TOM70, a well-studied Orf9b binding partner, as well as CDK2 (kinase) and cyclin B1 (CDK2 associated protein) studied here, are highlighted in yellow and grey, respectively.

### CDK2 is an Orf9b kinase

Of the three protein kinases discovered by K-CLIP, CDK2 stood out because cyclin-B1 co-enriched with CDK2 in the same independent trials at enrichment values exceeding 2-fold (**Table 1, Table S2A**, gray highlight). Cyclin-dependent kinases require cyclins for kinase activity.^26^ CDK2 often associates with cyclin E but is known to complex with cyclin B1 during the S and M phases of mitosis.^26^ Given that K-CLIP enriches both kinases and kinase associated proteins (**Figure 3A**), the co-enrichment of cyclin B1 strongly supports Orf9b-S50A phosphorylation-dependent enrichment of CDK2.

To validate CDK2 as an Orf9b kinase, *in vitro* kinase assays were performed with Orf9b using recombinant CDK2/cyclin E (CycE) purchased from two separate vendors. Although cyclin B1 is known to activate CDK2, no commercially available CDK2/cyclin B1 was available. Recombinant CDK2/cyclin E and ATP were incubated with FLAG-immunoprecipitated Orf9b-WT, Orf9b-S50A, Orf9b-S53A, or Orf9b-DM from transfected HEK293 cell lysates. Following kinase reaction, proteins were resolved on 16% SDS-PAGE, and phosphorylation was visualized with ProQ phosphoprotein stain. Although immunoprecipitated Orf9b was phosphorylated with ATP alone presumably by endogenous kinases (**Figure 4A**, lane 2), elevated phosphorylation of Orf9b-WT, Orf9b-S50A, and Orf9b-S53A was observed in the presence of recombinant CDK2/cyclin E (**Figure 4A**, compare lanes 3-6 to lane 2). Quantification of four independent trials documented significant 1.8-fold increase in Orf9b-WT and Orf9b-S50A phosphorylation relative to reactions without CDK2 and ATP (**Figure 4B**). A more modest but significant 1.2-fold increase in Orf9b-S53A phosphorylation was also observed (**Figure 4B**). Although these kinases were preferentially enriched with Orf9b-S50A, the similar fold increases in phosphorylation observed for both the S50A mutant and wild type Orf9b suggests that CDK2 also recognizes and phosphorylates Orf9b in its native form. Importantly, the data provide the first evidence that CDK2/cyclins directly phosphorylate Orf9b.

**Figure 4.**
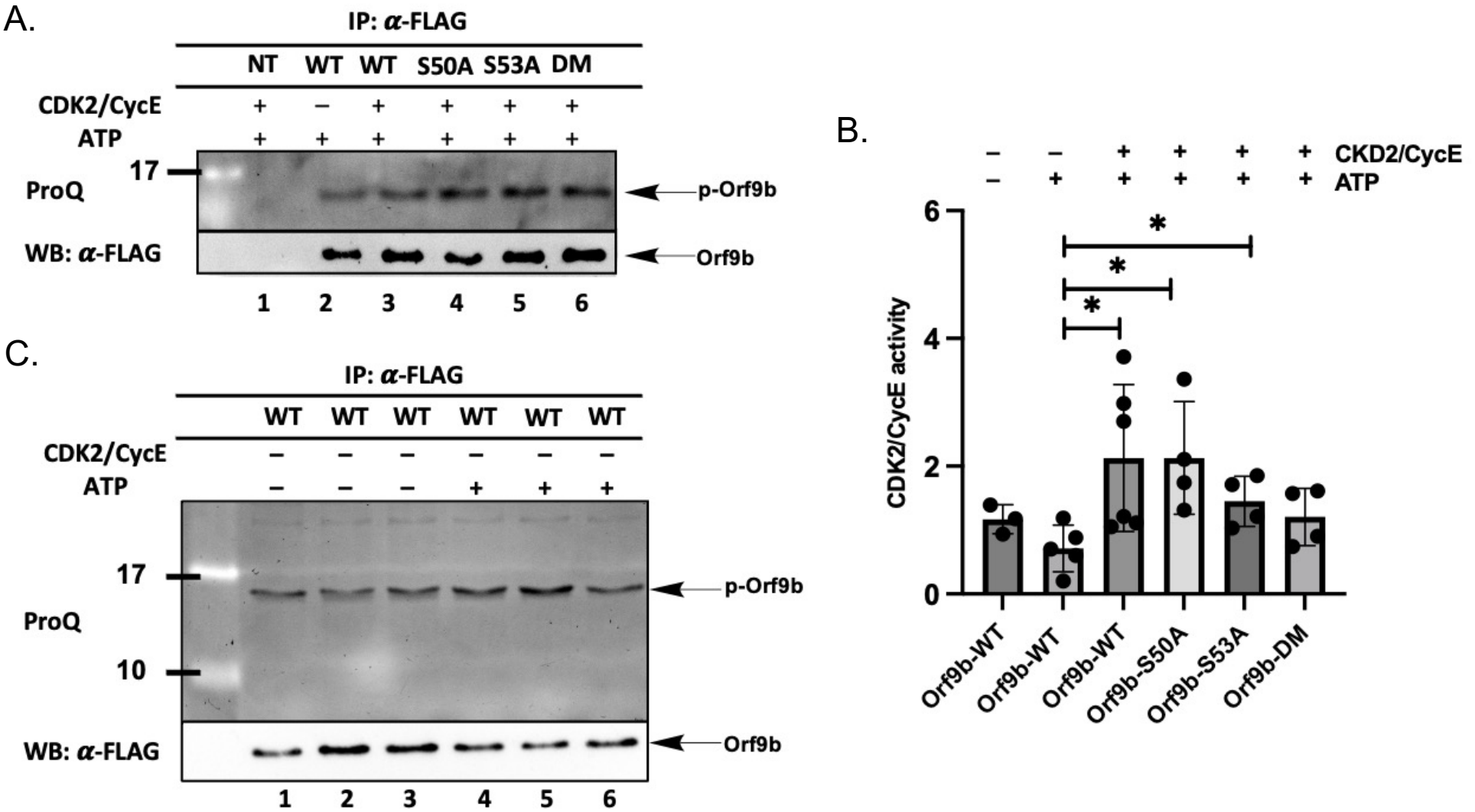
Validation of CDK2 as an Orf9b kinase. **A)** Orf9b immunoprecipitated via the FLAG tag from cell lysates of nontransfected (NT) cells or cells transfected to express wild type (WT), single mutants (S50A or S53A), or double mutant (S50A/S53A, DM) Orf9b were untreated or incubated with CDK2/cyclin E (CycE) and/or ATP, as indicated. Samples were separated by SDS-PAGE and analyzed by ProQ phosphoprotein stain or FLAG Western blot (α-FLAG). **B)** Because of varying Orf9b band intensities in the input (WB: α-FLAG), p-Orf9b band intensities in the ProQ gels were normalized to Orf9b band intensities in the FLAG western blot (WB: α-FLAG) and plotted with the mean, standard error, and one-way ANOVA. *p = <0.05 Replicate trials and quantified data are shown in **Figure S3. C)** Orf9b-WT immunoprecipitated via the FLAG tag from cell lysates of cells transfected to express wild type (WT) Orf9b were untreated or incubated with ATP, as indicated. Samples were separated by SDS-PAGE and analyzed by ProQ phosphoprotein stain or FLAG Western blot (α-FLAG).

Given the considerable phosphorylation of immunoprecipitated Orf9b with ATP alone (**Figure 4A**, lane 2), endogenous phosphorylation of Orf9b-WT was further explored. In the absence of CDK2 and ATP, immunoprecipitated Orf9b-WT showed basal phosphorylation in three replicates (**Figure 4C**, lanes 1-3). Although the addition of ATP appeared to increase phosphorylation in the absence of CDK2 (**Figure 4C**, lanes 4–6), quantification of the phosphorylation signals after normalization to the amount of immunoprecipitated Orf9b revealed phosphorylation levels comparable to those of basal endogenous phosphorylation (**Figure 4B**). Because immunoprecipitated Orf9b-WT from HEK293 was used as a substrate for the *in vitro* reactions, basal phosphorylation and endogenous phosphorylation by contaminating kinases is possible. The modest increases in Orf9b-WT and Orf9b-S50A phosphorylation by CDK2/cyclin E is explained by the presence of phosphorylation prior to treatment with the recombinant kinase enzyme.

### Kinase-catalyzed crosslinking and immunoprecipitation for associated protein discovery

Because Orf9b exists in both phosphorylated and non-phosphorylated forms, a distinction between phosphorylation-dependent and independent interactions is essential for a clearer understanding of the mechanisms employed by Orf9b for immune evasion. However, no reports directly investigated phosphorylation-dependent Orf9b binding by host proteins. Most studies focus on proteins that enrich with non-phosphorylated Orf9b, especially TOM70. However, the phosphatase PPM1A has been shown to bind Orf9b-WT and its phosphomimetic mutant, Orf9b-S53E, equally, indicating that some host proteins may also bind phosphorylated Orf9b.^14,27^ Non-kinase proteins in K-CLIP samples undergo proximity-based crosslinking near to the kinase-substrate complex (**Figure 3A**). Therefore, to address this knowledge gap, we analyzed the K-CLIP proteomics data for non-kinase proteins that enriched with p-Orf9b-S50A.

As a proof-of-concept, the proteomics results were initially analyzed for immunoprecipitation of TOM70 (**Table 1**, entry 2), a key component of innate immune signaling pathways and a known associated protein partner of Orf9b.^4^ Gratifyingly, TOM70 was enriched by all Orf9b-FLAG forms compared to nontransfected cells, consistent with co-immunoprecipitation. These results also align with previous reports that overexpression of Orf9b results in Orf9b:TOM70 interactions.^5^

Considering all three independent trials, Orf9b-WT displayed a 4-fold increase in TOM70 enrichment relative to nontransfected samples. In alignment with kinase-catalyzed biotinylation results (**Figure 2**), Orf9b-S50A displayed a slight but insignificant increased (*p* = 0.079) TOM70 enrichment relative to Orf9b-WT (**Figure 5A**). Importantly, Orf9b-S53A and Orf9b-DM showed 2- and 1.5-fold, respectively, decreased TOM70 enrichment relative to the Orf9b-WT (**Figure 5A**, *p* = 0.046 and 0.02), and 2.7-fold increased TOM70 enrichment in Orf9b-S50A relative to Orf9b-S53A. The reduced TOM70 binding by phosphorylation-deficient Orf9b-S53A and Orf9b-DM indicates that phosphorylation at S53 is critical for TOM70 interaction. Because Orf9b-S53E reduces Orf9b-TOM70 interactions in prior work, Orf9b phosphorylation at S53 was presumed to reduce TOM70 binding.^4,12^ However, our findings suggest that mutations to glutamate may not accurately mimic Orf9b phosphorylation at the S53 phosphosite.

**Figure 5.**
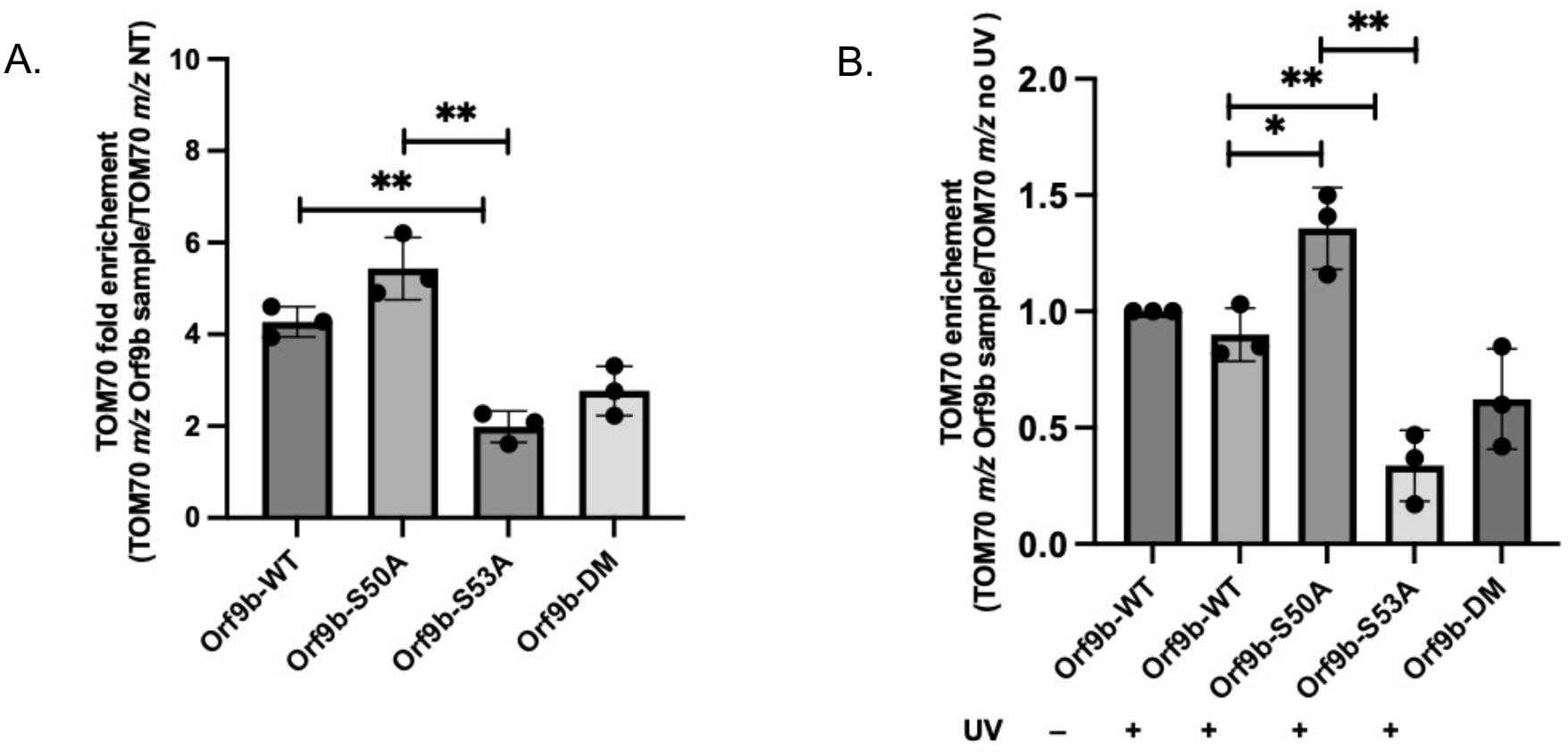
Orf9b:TOM70 enrichment from LC-MS/MS proteomics results. **A)** Orf9b transfection correlates with TOM70 enrichment. Fold enrichment was obtained by dividing raw intensity values of TOM70 in Orf9b-WT, Orf9b-S50A, Orf9b-S53A, and Orf9b-DM by the raw intensity values of TOM70 in nontransfected (NT) HEK293 lysates. One-way ANOVA revealed a statistically significant difference in enzyme activity among the groups. **B)** TOM70 enrichment correlates with S53 phosphorylation. Fold enrichment was obtained by dividing normalized TOM70 intensity values in crosslinked Orf9b-WT and Orf9b mutant lysates by normalized intensity values in uncrosslinked (no UV) Orf9b-WT lysates (\**p* = 0.026; \*\**p* = 0.0085 and 0.0018 from left to right). Both graphs show mean, standard error, and statistical significance using one-way ANOVA, which is shown in **Table S4**. *p = <0.05; \*\**p* = <0.01

To examine how Orf9b phosphorylation affects TOM70 enrichment, crosslinking-dependent (*i*.*e*., phosphorylation-dependent) interaction of Orf9b with TOM70 in K-CLIP samples was assessed by dividing normalized intensities of TOM70 in crosslinked samples by uncrosslinked Orf9b-WT (no UV) samples. Consistent with kinase-catalyzed biotinylation experiments (**Figure 2**), TOM70 enriched in Orf9b-S50A samples with a significant increase relative to Orf9b-WT (**Figure 5B**, 1.7-fold *p* = 0.026) and Orf9b-S53A (**Figure 5B**, 4-fold, *p* = 0.0018). Although TOM70 enrichment by Orf9b-S50A was observed without (**Figure 5A**) and with phosphorylation-dependent crosslinking (**Figure 5B**), higher enrichment in K-CLIP crosslinked compared to immunoprecipitated samples (4-fold vs 2.7-fold compared to Orf9b-S53A, **Figure 5**) suggests phosphorylation dependence. In contrast, Orf9b-WT showed no phosphorylation-dependent TOM70 enrichment (**Figure 5B**, with and without UV-catalyzed crosslinking), presumably due to Orf9b phosphosite saturation. The Orf9b-S53A mutant significantly reduces TOM70 enrichment which suggests that S53 phosphorylation plays a role in TOM70 binding. Together, kinase-catalyzed crosslinking with the S50A phosphorylation-enhancing mutant suggest that Orf9b phosphorylation at S53 is involved in stabilizing the Orf9b:TOM70 complex, which contrasts with the prevailing notion that Orf9b phosphorylation at S53 decreases TOM70 binding.

In addition to TOM70 and three Orf9b protein kinases, 80 associated proteins were enriched in a UV-dependent (*i*.*e*., phosphorylation-dependent) manner in at least two out of three independent trials (**Table S3**). Five of the associated proteins were present in all independent trials at greater than 2-fold enrichment (**Table 1, Table S3**). Validating the K-CLIP method, E3 ubiquitin-protein ligase, E3 UFL1, and 26S proteosome regulatory subunit (PSMC3) were also enriched (**Table S3**) and are known associated proteins of Orf9b from previous studies.^24^ The identification of previously validated Orf9b-interacting proteins (*e*.*g*., TOM70, UFL1, and PSMC3) provides strong independent support for the Orf9b kinases and associated proteins identified in this study.

To analyze the other associated proteins identified by K-CLIP, the biological roles of the 80 enriched proteins were manually identified, which indicated that p-Orf9b interacts with proteins spanning diverse cellular processes, including, predictably, immune response (**Table 2, Table S2B**). The function of the enriched associated proteins generally converged on protein maturation, immune activation, and DNA damage repair processes. Proteins involved in protein translation are especially overrepresented, and approximately 12% of the associated proteins have established roles in protein translation/maturation. Gene ontology analysis using PANTHER Gene Ontology (PAN-GO)^27^ similarly identified significant enrichment of proteins involved in ribosome disassembly (**Figure S4, Table S5**). For example, four enriched proteins are linked to mitochondrial functions (**Table 2**, green highlight), including GTP:AMP phosphotransferase AK3, a mitochondrial phosphotransferase that regulates nucleotide homeostasis. These results align with prior reports that Orf9b expression directly modulates mitochondrial biogenesis.^28^

**Table 2.** Biological Functions of Selected Enriched Kinases and Associated Proteins in Table 1*.

|  | **ACCESSION** | **PROTEIN** | **BIOLOGICAL FUNCTION** |
|---|---|---|---|
|  | **P0DTD2** | **ORF9b protein** | **SARS-CoV-2 nonstructural protein; reduce immune response in infected cells** |
|  | **O94826** | **Mitochondrial import receptor subunit TOM70 \*** | **Activates antiviral immune response by recruiting Hsp90-associated proteins to its N-terminal domain by regulating production of type I interferons (IFN-I)** |
| **Kinases** | **O95819** | **Mitogen-activated protein kinase kinase kinase kinase 4** | **Reduces CD8+ T cell activation and cytokine production** |
|  | **Q15418** | **Ribosomal protein S6 kinase alpha-1** | **Effector of mTOR signaling; involved in cellular energy homeostasis; show to exasperate inflamation in aging mice** |
|  | **Q9UHJ6** | **Sedoheptulokinase** | **A cytosolic enzyme that regulates macrophage polarization and differentiation through the pentose phosphate pathway.** |
|  | **P24941** | **Cyclin-dependent kinase 2** | **Promotes CD4<sup>+</sup> T-cell activation and differentiation by supporting cytokine (IL-2 and IFN-γ) production.** |
| **Kinase associated proteins** | **Q8N5C8** | **TGF-beta-activated kinase 1 and MAP3K7-binding protein 3** | **Necessary for activation of MAPKs and NF-κB pathways downstream of immune receptors; essential for cytokine and chemokine production** |
|  | **P14635** | **G2/mitotic-specific cyclin-B1** | **Regulation of cell mitosis in the G2/M transition phase (with CDK2); accumulates with NF-κB in irradiated epithelial cells** |
| **Associated Proteins** | **H3BR10** | **Small leucine-rich protein 1** | **Glycoprotein in the ECM; expression increases during infection; interact with chemokines and cytokines;** |
|  | **P14314** | **Glucosidase 2 subunit beta** | **Regulatory subunit of glucosidase II; involved in protein maturation and cilia formation in the extracellular matrix (ECM). Deletion results in a reduction of cytokine-cytokine receptor interactions** |
|  | **Q14CX7** | **N-alpha-acetyltransferase 25, NatB auxiliary subunit** | **Acetylates initial methionine during translation** |
|  | **P82650** | **28S ribosomal protein S22, mitochondrial\*** | **Essential for mitochondrial translation** |
|  | **Q9NWY4** | **Histone PARylation factor 1** | **Nuclear protein involved in DNA damage repair** |
|  | **P82650** | **28S ribosomal protein S22, mitochondrial\*** | **Component of the small ribosomal subunit in the mitochnodria/ required for assembly of mitochondiral translation complex** |
|  | **Q7Z2W9** | **39S ribosomal protein L21, mitochondrial\*** | **Component of mitochondrial translation complex** |
|  | **Q9BY42** | **Replication termination factor 2** | **Protein translation termination** |
|  | **Q9UIJ7** | **GTP:AMP phosphotransferase AK3, mitochondrial\*** | **Responsible for nucleotide homeostasis in mitochondria** |
|  | **Q969S9** | **Ribosome-releasing factor 2, mitochondrial\*** | **Mitochondrial GTPase for diassembly of ribosomes and mRNA** |
|  | **Q9H2K0** | **Translation initiation factor IF-3, mitochondrial\*** | **Equiplibrium of ribosome subunits for protein synthesis initiation** |
|  | **Q8WU68** | **Splicing factor U2AF 26 kDa subunit** | **Pre-mRNA processing; activates exon skipping in T-cell activation** |
|  | **O60524** | **Nuclear export mediator factor NEMF** | **Ribosomal quality control throug extraction of stalled synthesis and proteosomal degradation** |
|  | **Q9UBQ5** | **Eukaryotic translation initiation factor 3 subunit K** | **Required for protein synthesis initiation** |

\* Yellow: proteins with prior validation as Orb9b interacting proteins; green: involved in protein translation; (\*): mitochondrial protein; gray: selected for validation. Proteins associated with T-cell activation, cytokine production, and macrophage polarization as indicated in the biological function column, are linked to immune response pathways.<sup>29</sup> Additional references for biological functions are included in Table S2B.

## Discussion

With a recognized role as an immune antagonist in COVID-19 disease, identification of host proteins recruited by Orf9b for immune evasion is critical. Host proteins that bind non-phosphorylated Orf9b (*e*.*g*., TOM70, E3 ligase) are established,^8,28^ but little is known about the role of phosphorylated Orf9b or its host binding partners. Additionally, the identity of human kinases that regulate innate immune response through site-specific phosphorylation of Orf9b at S53 are unknown. Here, K-CLIP and ATP analogs were used to explore the phosphorylation-dependent interactions and kinases of Orf9b.

Initially, Orf9b phosphorylation was assessed using ATP-biotin, where increased biotinylation of Orf9b-S50A compared to Orf9b-WT was observed for the first time (**Figure 2**). We hypothesize that mutating S50 to alanine enables kinases to access the primary phosphosite (S53), perhaps by avoiding phosphorylation-suppressing modification at S50. In fact, phosphorylation at one site can suppress phosphorylation at a second site.^30^ Alternatively, S50A mutations might induce conformational changes that stabilize otherwise transient protein-protein interactions between Orf9b-S50A and host proteins.^7,10^ Due to close proximity, S50A mutation might result in local conformational changes that improve kinase recognition leading to increased phosphorylation at S53. Similarly, phosphorylated S53 in Orf9b-S50A could be more exposed leading to stronger interactions with host partners.

Exploiting the phosphorylation-enhancing effect of Orf9b-S50A, kinase-substrate crosslinking (K-CLIP) and proteomics were used to uncover three new kinase enzymes, MAPK4, RPS6K, and CDK2, as Orf9b kinases (**Figure 3**). To validate the proteomics results, *in vitro* reactions documented a 1.8-fold increase in phosphorylation of immunoprecipitated Orf9-WT and Orf9b-S50A by recombinant CDK2/cyclin E (**Figure 4**). Orf9b has been linked to decreased interferon production,^4^ while CDK2 has also been shown to modulate cytokine production in cancer and retroviral infections.^31,32^ Combined, a model emerges suggesting collaboration between Orf9b and CDK2 to regulate cytokine production, which can influence immunity. Beyond cytokine production, CDK2/cyclin B isolation by K-CLIP implicates a potential role for Orf9b in modulating mitosis, particularly during the S phase when cyclin B1 accumulates.^26^

Kinase-catalyzed crosslinking with K-CLIP enriches kinase associated proteins, in addition to kinases. In fact, 80 associated proteins were isolated with p-Orf9b-S50A in K-CLIP and proteomics experiments, including TOM70. Based on published crystal structures, Orf9b, which typically exists as a homodimer, binds to a hydrophobic pocket at the C-terminal of TOM70 (PDB id: 7dhg). In the TOM70:Orf9b complex, Orf9b is not modified by phosphorylation, suggesting a baseline affinity for TOM70 in its non-phosphorylated state (**Figure S5**). However, our findings show that TOM70 also binds phosphorylated Orf9b, which is supported by increased TOM70 enrichment with the phosphorylation-enhancing mutant Orf9b-S50A but decreased enrichment with Orf9b-S53A (**Figure 5**). The enrichment of TOM70 with Orf9b-S50A (**Figure 5**) and validation of CDK2 as an Orf9b kinase (**Figure 4**) demonstrate that proteins enriched by K-CLIP with Orf9b-S50A represent proteins that interact with Orf9b-WT. As a result, proteins enriched with Orf9b-S50A might benefit from enhanced phosphorylation-dependent interactions between Orf9b-WT and host proteins. Orf9b-S50A can thus be used to infer how Orf9b-WT interacts with host proteins in cells infected by SARS-CoV-2 in future studies.

The three Orf9b protein kinases discovered here have established roles in immune response pathways through T cell activation and cytokine production. T-cell activation stimulates cytokine production, which promotes coordinated immune response^29^ (**Table S2B**, kinase entries). Beyond protein kinases, the list of identified kinases includes sedoheptulokinase (**Table 1**, kinase entry 5), a small molecule sugar kinase important for macrophage maturation processes, which suggests that Orf9b attenuates immune response by interrupting multiple pathways. In addition to immune response, Orf9b-S50A also isolated proteins and enzymes involved in protein translation and ribosome disassembly, including in the mitochondria (**Table 2, Figure S4, Table S5**). Proteins and enzymes critical for immune activation and DNA damage repair processes were also enriched. In addition to dysregulation of innate immune response, Orf9b might disrupt protein translation/maturation, nucleotide homeostasis, mitochondrial respiration, mitosis, and DNA damage repair processes that contribute to severe COVID-19 disease outcomes (**Table 2**).

## Conclusion

The SARS-CoV-2 accessory protein Orf9b attenuates innate immune response in infected cells, which is influenced by phosphorylation at S50 and S53. We employed a chemical biology approach using ATP analogs to monitor Orf9b phosphorylation. Initially, kinase-catalyzed biotinylation revealed higher phosphorylation of Orf9b-S50A compared to the Orf9b-WT and Orf9b-S53A, which suggests that S50A is a phosphorylation-enhancing mutation. Exploiting the Orf9b-S50A mutant, kinase-catalyzed crosslinking and immunoprecipitation (K-CLIP) with proteomics discovered 84 phosphorylation-dependent associated proteins of p-Orf9b, including TOM70. These findings challenge the consensus that p-Orf9b has reduced interaction with TOM70. Instead, the enrichment of associated proteins by Orf9b-S50A suggests that phosphorylation increases affinity for some host factors. The variety of enriched host partners suggest previously unrecognized roles of phosphorylated Orf9b in mitochondrial protein translation/maturation, mitochondrial respiration, nucleotide homeostasis, mitosis, and DNA repair processes (**Table 2**). Importantly, K-CLIP with Orf9b-S50A identified three protein kinases (CDK2, MAPK4, and RPS6K), and CDK2 was validated as an Orf9b kinase. Given the extensive development and clinical characterization of kinase inhibitors,^30^ Orf9b kinases represent an underexplored class of therapeutic targets that could treat COVID-19 by restoring host antiviral immune signaling.

## Acknowledgements

We acknowledge the Proteomics Facility Core at Wayne State University for assistance with mass spectrometry proteomics analysis.

## Author information

## References

1. Steiner, S. et al. SARS-CoV-2 biology and host interactions. Nat. Rev. Microbiol. 22, 206–225 (2024).

2. Number of COVID-19 Deaths Reported to WHO (Cumulative Total). https://data.who.int/dashboards/covid19/deaths.

3. V’kovski, P., Kratzel, A., Steiner, S., Stalder, H. & Thiel, V. Coronavirus biology and replication: implications for SARS-CoV-2. Nat. Rev. Microbiol. 19, 155–170 (2021).

4. Thorne, L. G. et al. Evolution of enhanced innate immune evasion by SARS-CoV-2. Nature 602, 487–495 (2022).

5. Jiang, H. et al. SARS-CoV-2 Orf9b suppresses type I interferon responses by targeting TOM70. Cell. Mol. Immunol. 17, 998–1000 (2020).

6. Ren, Z. et al. Regulation of MAVS expression and signaling function in the antiviral innate immune response. Front. Immunol. 11, 1030 (2020).

7. Gao, X. et al. Crystal structure of SARS-CoV-2 Orf9b in complex with human TOM70 suggests unusual virus-host interactions. Nat. Commun. 12, 2843 (2021).

8. Sherer, N. et al. Molecular mechanism by which SARS-CoV-2 Orf9b suppresses the Tom70-Hsp90 interaction to evade innate immunity. Sci. Adv. 12, eaee5276 (2026).

9. Shi, C. et al. SARS-coronavirus open reading frame-9b suppresses innate immunity by targeting mitochondria and the MAVS/TRAF3/TRAF6 signalosome. J. Immunol. 193, 3080–3089 (2014).

10. Jin, X. et al. Structural characterization of SARS-CoV-2 dimeric ORF9b reveals potential fold-switching trigger mechanism. Sci. China Life Sci. 66, 152–164 (2023).

11. Bouhaddou, M. et al. The global phosphorylation landscape of SARS-CoV-2 infection. Cell 182, 685–712.e19 (2020).

12. Brandherm, L. et al. Phosphorylation of SARS-CoV-2 Orf9b regulates its targeting to two binding sites in TOM70 and recruitment of Hsp90. Int. J. Mol. Sci. 22, (2021).

13. Cheng, N. et al. Protein post-translational modification in SARS-CoV-2 and host interaction. Front. Immunol. 13, (2023).

14. Xie, L. et al. Sarbecoviruses suppress innate immunity by recruiting PPM1A to modulate STAT2 and ORF9b phosphorylation. Adv. Sci. e78023 (2026).

15. Macek, B. et al. Phosphoproteome analysis of E. coli reveals evolutionary conservation of bacterial Ser/Thr/Tyr phosphorylation. Mol. Cell. Proteomics. 7, 299–307 (2008).

16. Homma, D., Limlingan, S. J. M., Saito, T. & Ando, K. SARS-CoV-2-derived protein Orf9b enhances MARK2 activity via interaction with the autoinhibitory KA1 domain. FEBS Lett. 598, 2385–2393 (2024).

17. Gordon, D. E. et al. A SARS-CoV-2 protein interaction map reveals targets for drug repurposing. Nature 583, 459–468 (2020).

18. Sui, L. et al. SARS-CoV-2 membrane protein inhibits type I interferon production through ubiquitin-mediated degradation of TBK1. Front. Immunol. 12, 662989 (2021).

19. Latham, B. D., Geffert, R. M. & Jackson, K. D. Kinase inhibitors FDA approved 2018–2023: Drug targets, metabolic pathways, and drug-induced toxicities. Drug Metab. Dispos. 52, 479–492 (2024).

20. Gerard Manning, David B. Whyte, Ricardo Martinez, Tony Hunter & Sucha Sudarsanam. The protein kinase complement of the human genome. Science. 298, 1912–1934 (2002).

21. Sugiyama, N., Imamura, H. & Ishihama, Y. Large-scale discovery of substrates of the human kinome. Sci. Rep. 9, 10503 (2019).

22. Beltman, R. J. & Pflum, M. K. H. Kinase-catalyzed crosslinking and immunoprecipitation (K-CLIP) to explore kinase-substrate pairs. Curr. Protoc. 2, e539 (2022).

23. Garre, S., Gamage, A. K., Faner, T. R., Dedigama-Arachchige, P. & Pflum, M. K. H. Identification of kinases and interactors of p53 using kinase-catalyzed cross-linking and immunoprecipitation. J. Am. Chem. Soc. 140, 16299–16310 (2018).

24. Senevirathne, C., Green, K. D. & Pflum, M. K. H. Kinase-catalyzed biotinylation of peptides, proteins, and lysates. Curr. Protoc. Chem. Biol. 4, 83–100 (2012).

25. Suwal, S., Senevirathne, C., Garre, S. & Pflum, M. K. H. Structural analysis of ATP analogues compatible with kinase-catalyzed labeling. Bioconjug. Chem. 23, 2386–2391 (2012).

26. Hwang, A., Maity, A., McKenna, W. G. & Muschel, R. J. Cell cycle-dependent regulation of the cyclin B1 promoter. J. Biol. Chem. 270, 28419–28424 (1995).

27. Feuermann, M. et al. A compendium of human gene functions derived from evolutionary modelling. Nature 640, 146–154 (2025).

28. Yu, M., Li, J., Gao, W., Li, Z. & Zhang, W. Multiple E3 ligases act as antiviral factors against SARS-CoV-2 via inducing the ubiquitination and degradation of ORF9b. J. Virol. 98, (2024).

29. Dong, C. Cytokine regulation and function in T cells. Annu. Rev. Immunol. 39, 51–76 (2021).

30. Gray, E. E., Guglietta, R., Khakh, B. S. & O’Dell, T. J. Inhibitory interactions between phosphorylation sites in the C terminus of α-amino-3-hydroxy-5-methyl-4-isoxazolepropionic acid-type glutamate receptor GluA1 subunits. J. of Biol. Chem. 289, 14600–14611 (2014).

31. Chen, Y. et al. CDK2 inhibition enhances antitumor immunity by increasing IFN response to endogenous retroviruses. Cancer Immunol. Res. 10, 525–539 (2022).

32. Cingöz, O. & Goff, S. P. Cyclin-dependent kinase activity is required for type I interferon production. Proc. Natl. Acad. Sci. U. S. A. 115, E2950–E2959 (2018).

