## Supplemental Figures for "Identification of SARS-CoV-2 Orf9b kinases and phosphorylation-dependent host protein interactions"

### Table of Contents

**Figure S1**. ATP-biotinylation of HEK293 cell lysates transfected with Orf9b-FLAG ... S2
**Figure S2**. Kinase-catalyzed crosslinking and immunoprecipitation (K-CLIP) and proteomics. S4
**Figure S3**. Validation of CDK2 as an Orf9b kinase ... S6
**Figure S4**. Gene Ontology (GO) enrichment using PANTHER ... S8
**Figure S5.** Cyrstal structure of Orf9b:TOM70 highlighting S50 and S53 ... S9

**A.**

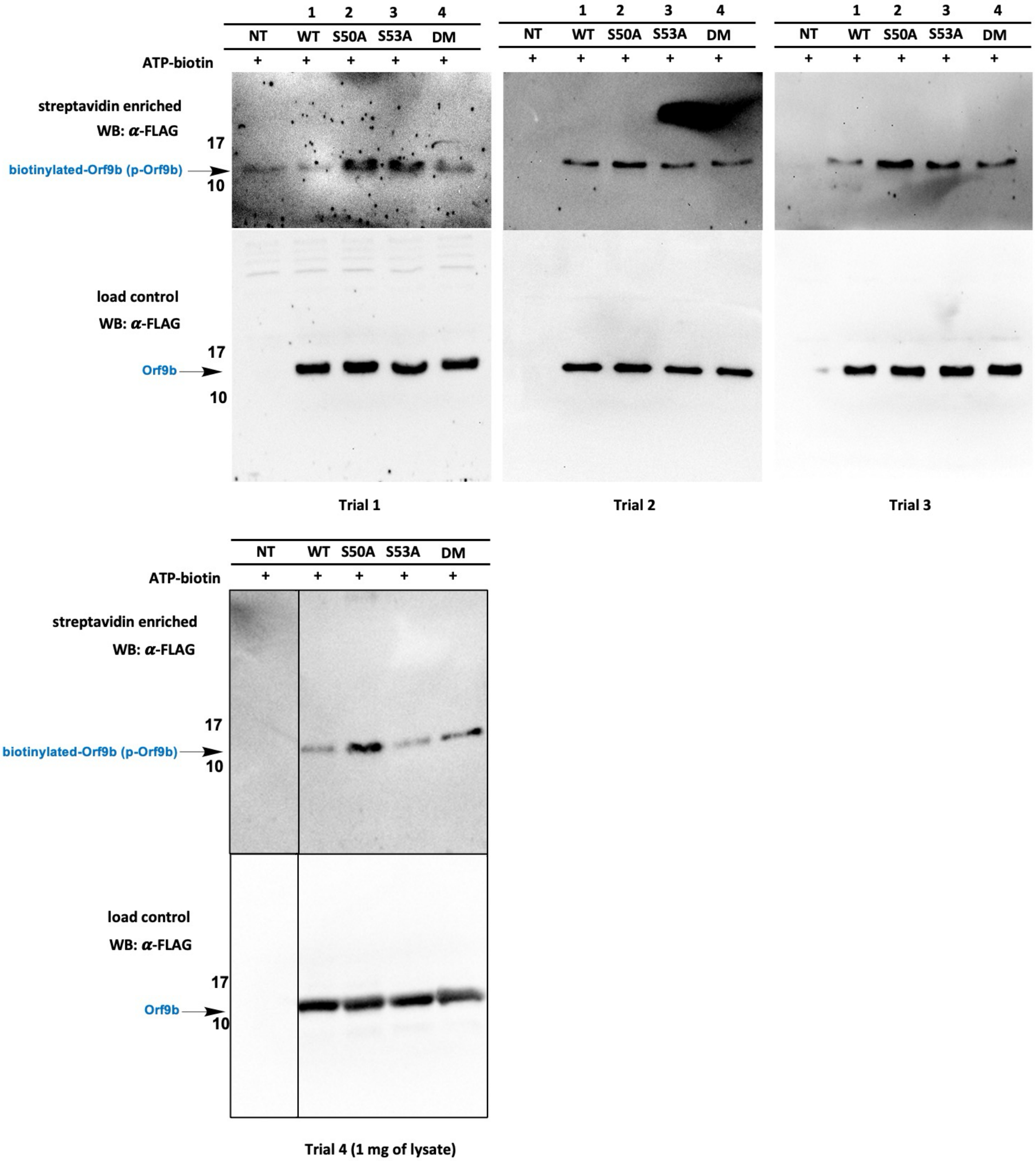

**B. Raw Band density values for biotinylated Orf9b after enrichment**

| | Trial 1 | Trial 2 | Trial 3 | Trial 4 |
| --- | --- | --- | --- | --- |
| **Orf9b-WT** | 3942 | 5263 | 10792 | 3508 |
| **Orf9b-S50A** | 4782 | 7146 | 21700 | 5680 |
| **Orf9b-S53A** | 4939 | 5882 | 19923 | 2372 |
| **Orf9b-DM** | 3962 | 6149 | 16101 | 3346 |

**Normalized band density values for biotinylated Orf9b after enrichment (normalized to Orf9b-WT)**

| | Trial 1 | Trial 2 | Trial 3 | Trial 4 | Mean | Std. error |
|---|---|---|---|---|---|---|
| **Orf9b-WT** | 100 | 100 | 100 | 100 | 100 | 0 |
| **Orf9b-S50A** | 121 | 136 | 201 | 162 | 153 | 35 |
| **Orf9b-S53A** | 125 | 112 | 185 | 68 | 141 | 48 |
| **Orf9b-DM** | 101 | 117 | 149 | 95 | 122 | 24 |

**Figure S1. ATP-biotinylation of HEK293 cell lysates transfected with Orf9b-FLAG**. **A)** Cell lysates from non-transfected (NT) cells or cells transfected to express wild type (WT), single mutant (S50A or S53A), or double mutant (S50A/S53A, DM) Orf9b were incubated with ATP-biotin and enriched with streptavidin in four independent trials (three trials of reactions with 0.5 mg of lysate and a fourth trial with 1 mg of lysate) followed by western blotting with a FLAG monoclonal antibody. Input protein prior to enrichment is also shown in the bottom gel images as a load controls. The blot from Trial 2 is presented in the manuscript as representative of all trials. **B)** Raw and normalized band density values from western blots used for quantification and statistical analyses in GraphPad Prism. The mean and standard error shown are plotted in **Figure 2B** of the manuscript.

**A.**

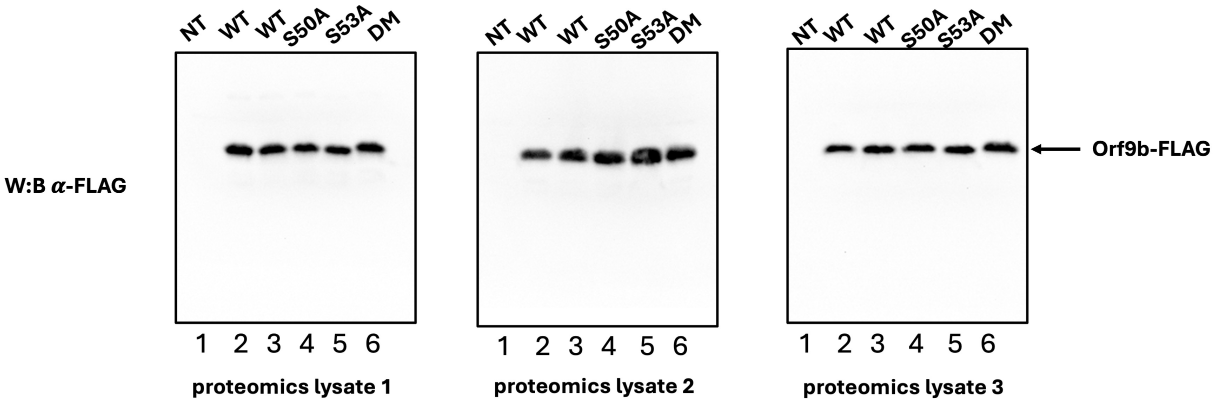

**B.**

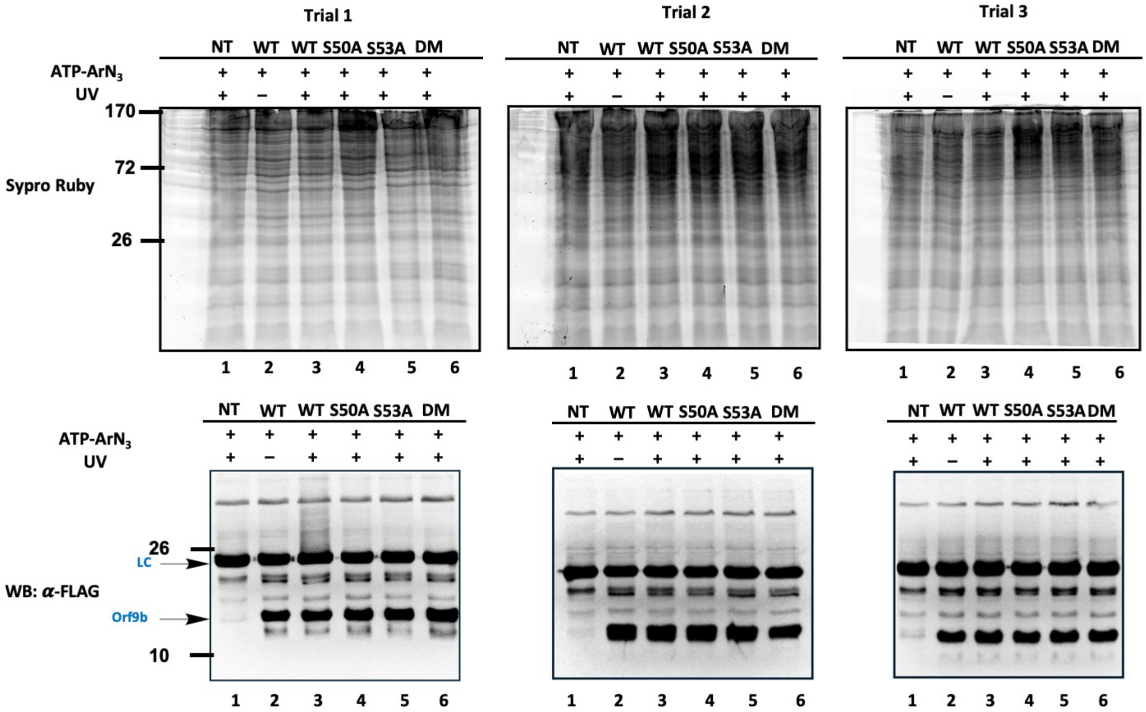

**Figure S2. Kinase-catalyzed crosslinking and immunoprecipitation (K-CLIP) and proteomics**. **A)** Orf9b-FLAG expression in lysates used for K-CLIP and proteomics. After enrichment via the FLAG tag, bands were visualized using a FLAG monoclonal antibody and western blotting (WB: (α-FLAG). **B)** Three independent K-CLIP and proteomics trials. Cell lysates from nontransfected (NT) cells or cells transfected to express wild type (WT), single mutant (S50A or S53A), or double mutant (S50A/S53A, DM) Orf9b-FLAG were incubated with ATP-arylazide under UV light and visualized with Sypro Ruby total protein stain. After enrichment via the FLAG tag, bands were visualized with western blotting with a FLAG antibody as an immunoprecipitation control. LC is the light chain band of the FLAG antibody used to enrich Orf9b. Truncated images of the Sypro-stained gel and blot from Trial 1 are presented in the manuscript in **Figure 3B** as representative of all trials.

**A.**

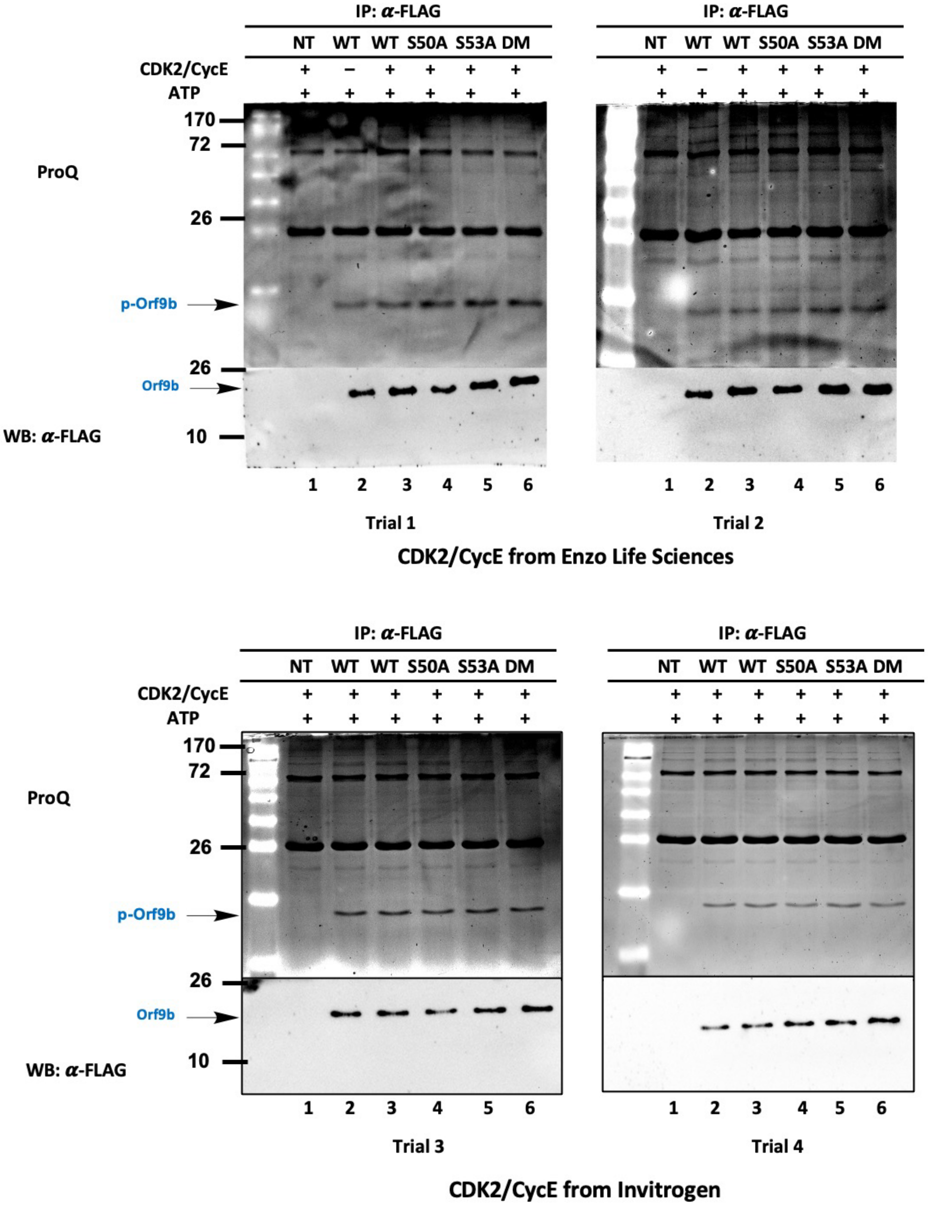

IP: α-FLAG
NT WT WT S50A S53A DM
CDK2/CycE + – + + + +
ATP + + + + + +
170
72
ProQ
26
p-Orf9b
26
Orf9b
WB: α-FLAG
10
1 2 3 4 5 6
Trial 1
IP: α-FLAG
NT WT WT S50A S53A DM
+ – + + + +
+ + + + + +
1 2 3 4 5 6
Trial 2
CDK2/CycE from Enzo Life Sciences
IP: α-FLAG
NT WT WT S50A S53A DM
CDK2/CycE + + + + + +
ATP + + + + + +
170
72
ProQ
26
p-Orf9b
26
Orf9b
WB: α-FLAG
10
1 2 3 4 5 6
Trial 3
IP: α-FLAG
NT WT WT S50A S53A DM
+ + + + + +
+ + + + + +
1 2 3 4 5 6
Trial 4
CDK2/CycE from Invitrogen

**B.**

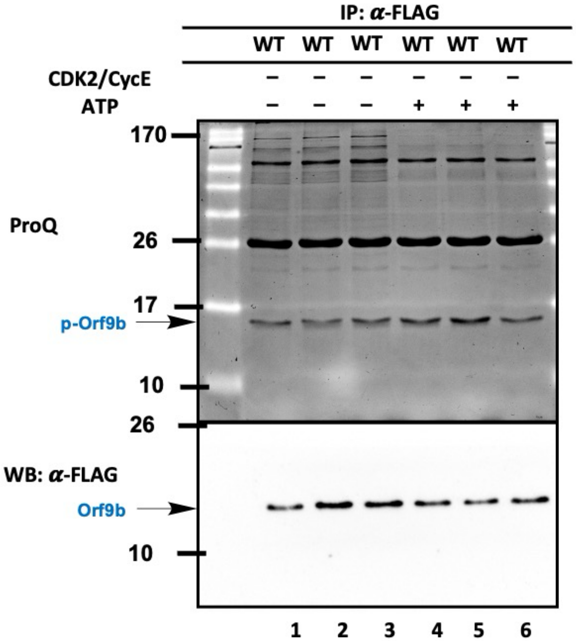

**C. Band density values of p-Orf9b and Or9b in CDK2/cyclin E validation experiments**

| Negative controls for Orf9b phosphorylation by CDK2 | | | | | | | |
|---|---|---|---|---|---|---|---|
| Orf9b band densities from Orf9b WB with $\alpha$-FLAG | | | | | | | |
| | **Trial 1** | **Trial 2** | **Trial 3** | **Trial 1 (Enzo)** | **Trial 2 (Enzo)** | **Mean** | **Std. error** |
| Orf9b-WT (no ATP, no CDK2) | 10301 | 8427 | 12807 | | | 10512 | 2198 |
| Orf9b-WT (with ATP, no CDK2) | 13964 | 15800 | 8157 | 6377 | 4389 | 9737 | 4925 |
| p-Orf9b band densities from ProQ stained gels | | | | | | | |
| | **Trial 1** | **Trial 2** | **Trial 3** | **Trial 1 (Enzo)** | **Trial 2 (Enzo)** | **Mean** | **Std. error** |
| Orf9b-WT (no ATP, no CDK2) | 12135 | 11686 | 11998 | | | 11940 | 230 |
| Orf9b-WT (with ATP, no CDK2) | 12322 | 13234 | 11717 | 10909 | 20022 | 13641 | 3667 |
| p-Orf9b ProQ band densities normalized to $\alpha$-FLAG Orf9b WB band intensities | | | | | | | |
| | **Trial 1** | **Trial 2** | **Trial 3** | **Trial 1 (Enzo)** | **Trial 2 (Enzo)** | **Mean** | **Std. error** |
| Orf9b-WT (no ATP, no CDK2) | 1.2 | 1.4 | 0.9 | | | 0.9 | 0.2 |
| Orf9b-WT (with ATP, no CDK2) | 0.9 | 1.2 | 0.7 | 0.6 | 0.2 | 0.7 | 0.3 |

| Orf9b phosphorylation by CDK2 | | | | | | |
|---|---|---|---|---|---|---|
| Raw Orf9b band densities from Orf9b WB with $\alpha$-FLAG | | | | | | |
| | **Trial 1** | **Trial 2** | **Trial 3** | **Trial 4** | **Mean** | **Std. error** |
| Orf9b-WT (with ATP and CDK2) | 9307 | 6777 | 7347 | 5216 | 7162 | 1690 |
| Orf9b-WT (with ATP and CDK2) | | | 6927 | 7125 | 7026 | 140 |
| Orf9b-S50A (with ATP and CDK2) | 6547 | 6138 | 5714 | 9040 | 6860 | 1493 |

| | | | | | | |
|---|---|---|---|---|---|---|
| Orf9b-S53A (with ATP and CDK2) | 10056 | 11618 | 7799 | 11716 | 10297 | 1831 |
| Orf9b-DM (with ATP and CDK2) | 14264 | 13355 | 10728 | 12953 | 12825 | 1502 |
| Raw p-Orf9b band densities from ProQ stained gels | | | | | | |
| | **Trial 1** | **Trial 2** | **Trial 3** | **Trial 4** | **Mean** | **Std. error** |
| Orf9b-WT (with ATP and CDK2) | 11289 | 20223 | 7703 | 19327 | 14636 | 6123 |
| Orf9b-WT (with ATP and CDK2) | N/A | N/A | 7676 | 19221 | 13449 | 8164 |
| Orf9b-S50A (with ATP and CDK2) | 11393 | 20647 | 7500 | 19055 | 14649 | 6248 |
| Orf9b-S53A (with ATP and CDK2) | 12155 | 21461 | 8067 | 19980 | 15416 | 6377 |
| Orf9b-DM (with ATP and CDK2) | 12865 | 21482 | 7941 | 20320 | 15652 | 6403 |
| p-Orf9b band densities normalized to Orf9b WB band intensities with $\alpha$-FLAG | | | | | | |
| | **Trial 1** | **Trial 2** | **Trial 3** | **Trial 4** | **Mean** | **Std. error** |
| Orf9b-WT (with ATP and CDK2) | 1.2 | 3.0 | 1.0 | 3.7 | 2.2 | 1.3 |
| Orf9b-WT (with ATP and CDK2) | N/A | N/A | 1.1 | 2.7 | 1.9 | 1.1 |
| Orf9b-S50A (with ATP and CDK2) | 1.7 | 3.4 | 1.3 | 2.1 | 2.1 | 0.9 |
| Orf9b-S53A (with ATP and CDK2) | 1.2 | 1.8 | 1.0 | 1.7 | 1.4 | 0.4 |
| Orf9b-DM (with ATP and CDK2) | 0.9 | 1.6 | 0.7 | 1.6 | 1.2 | 0.4 |

**Summary of CDK2/CycE activity**

| Summary of all replicates: p-Orf9b band densities normalized to Orf9b WB band intensities with $\alpha$-FLAG | | | | | | | | |
|---|---|---|---|---|---|---|---|---|
| **Replicate** | **1** | **2** | **3** | **4** | **5** | **6** | **Mean** | **Std. error** |
| Orf9b-WT (no ATP, no CDK2) | 1.2 | 1.4 | 0.9 | | | | 1.2 | 0.2 |
| Orf9b-WT (with ATP, no CDK2) | 0.9 | 1.2 | 0.7 | 0.6 | 0.2 | | 0.7 | 0.4 |
| Orf9b-WT (with ATP and CDK2) | 1.2 | 3.0 | 1.0 | 3.7 | 1.1 | 2.7 | 2.1 | 1.1 |
| Orf9b-S50A (with ATP and CDK2) | 1.7 | 3.4 | 1.3 | 2.1 | | | 2.1 | 0.9 |
| Orf9b-S53A (with ATP and CDK2) | 1.2 | 1.8 | 1.0 | 1.7 | | | 1.4 | 0.4 |
| Orf9b-DM (with ATP and CDK2) | 0.9 | 1.6 | 0.7 | 1.6 | | | 1.2 | 0.4 |

**Figure S3. Validation of CDK2 as an Orf9b kinase**. **A)** Cell lysates from non-transfected (NT) cells or cells transfected to express wild type (WT), single mutant (S50A or S53A), or double mutant (S50A/S53A, DM) Orf9b were incubated with ATP in the absence or presence of CDK2/cyclin E (CDK2/CycE purchased from Enzo Life Sciences or Invitrogen). Samples were analyzed by ProQ phosphostain or FLAG western blot after resolving by SDS-PAGE. Truncated gel images from Trial 1 are shown in **Figure 4A** as a representative trial of the replicates shown here. **B)** Cell lysates from HEK293 cells transfected to express wild type (WT) were untreated or incubated with ATP before SDS-PAGE separation and visualized with ProQ phosphoprotien stain or western blotting ($\alpha$-FLAG). Lanes 1-3 show endogenous Orf9b phosphorylation in the absence of CDK2 and ATP. Recombinant CDK2/CycE negative controls are shown in lanes 4-6 where wild-type Orf9b is incubated with only ATP. Truncated gel images are shown in **Figure 4C** of the manuscript. **C)** Because of varying Orf9b band intensities in the input (WB: $\alpha$-FLAG), p-Orf9b band intensities were normalized by dividing p-Orf9b band intensity in the ProQ-stained gel by

Orf9b band intensities in the FLAG western blot (WB: $\alpha$-FLAG). Quantification of the four independent trials, mean, and standard error are shown, all of which are plotted in **Figure 4B** of the manuscript.

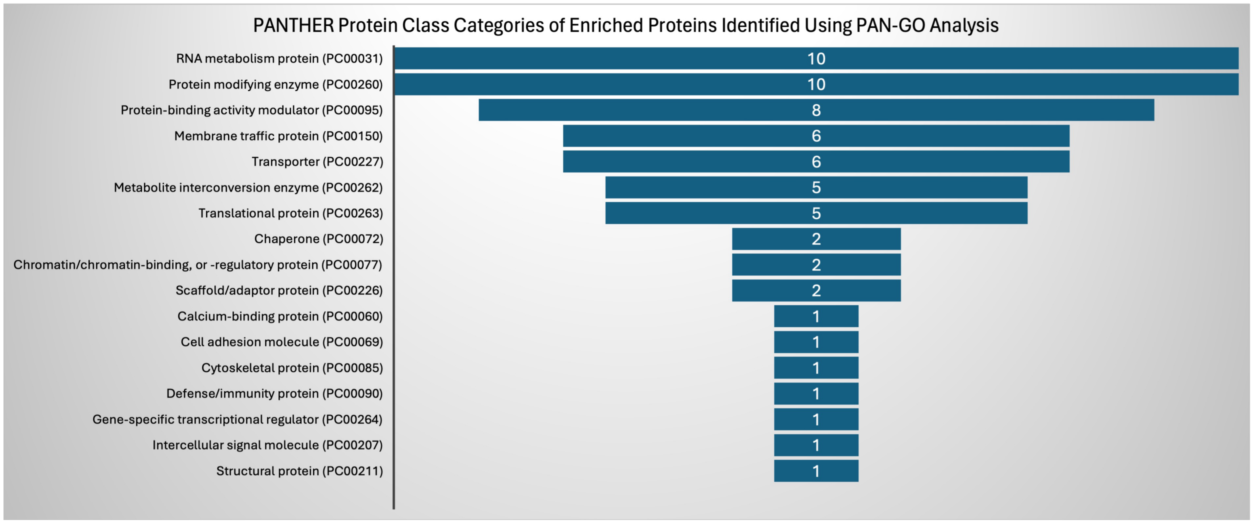

| GO biological process | GO ID | Reference proteins (n) | Enriched proteins (n) | Expected (n) | Fold enrichment | P value | FDR-adjusted P value |
| --- | --- | --- | --- | --- | --- | --- | --- |
| Ribosome disassembly | GO:0032790 | 10 | 3 | 0.04 | 75.29 | $7.17 \times 10^{-6}$ | 0.0494 |

**Figure S4**. **Gene Ontology (GO) enrichment using PANTHER**. Enrichment analysis performed using the PANTHER PAN-GO classification system. Figures inside the blue bars represent the number of proteins enriched by proteomics belonging to the PANTHER class identified to the left. Significantly enriched GO protein groups were identified using Fisher's exact test with false discovery rate (FDR) correction. GO terms with FDR-adjusted $p<0.05$ were considered statistically significant.

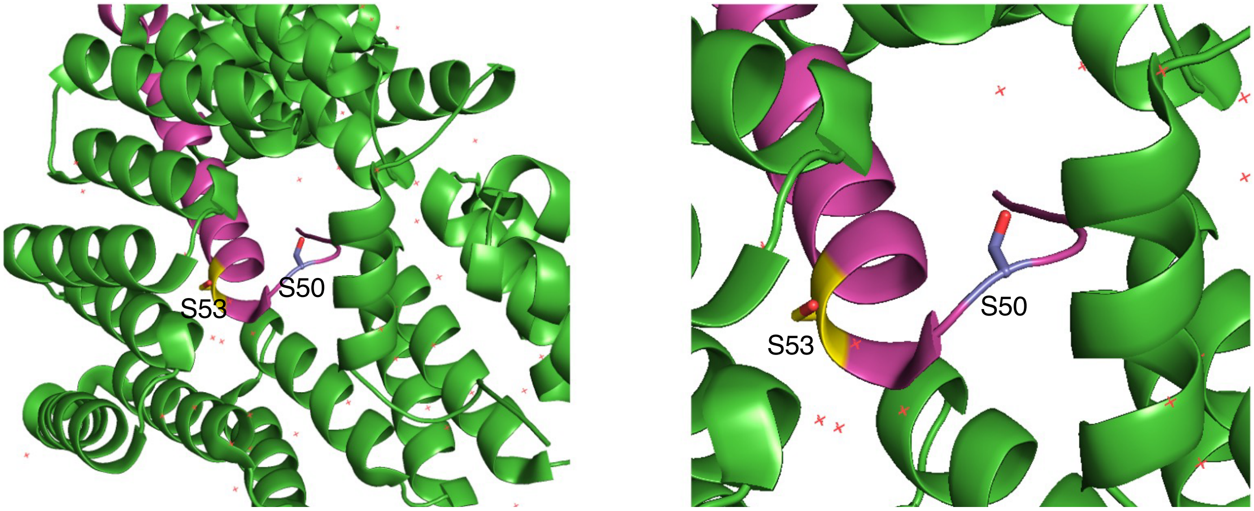

**Figure S5. Cyrstal structure of Orf9b:TOM70 highlighting S50 and S53**. The structure of Orf9b-WT (pink helical protein) bound to a hydrophobic pocket at the C-terminal of TOM70 (green helical protein) adopted from PDB id 7dhg (Ref 7). The phosphosites investigated in this work are S50 (highlighted in purple) and S53 (highlighted in yellow). The image on the right shows a magnified view of the region containing the phosphorylation sites investigated in this work.
